# Genomic insights into the evolution of gene families involved in piperine biosynthesis in *Piper nigrum* and three Sri Lankan endemic *Piper* species

**DOI:** 10.64898/2026.12.17.774756

**Authors:** Dominik Metschina, Daria Shipilina, Luiz Augusto Dos Santos-Cauz, Johann Schinnerl, Markus Bacher, Michael H. J. Barfuss, Bhathiya Gopallawa, Deepthi Yakandawala, Mark W. Chase, Rosabelle Samuel

## Abstract

The evolution of plant specialized metabolites is shaped by cycles of gene duplication, neofunctionalization, and loss, yet tracing these dynamics at allelic resolution across related species has rarely been possible outside model systems. We combined phytochemical and genomic data to gain a better understanding of the biosynthetic pathway of piperine in *Piper nigrum*, two closely related, endemic species of *Piper* from Sri Lanka, and a third more distantly related species. Piperine, the pungent alkaloid of black pepper (*Piper nigrum*), can be produced by specialized piperine synthases or broadly specific piperamide synthases, but how these pathways evolved in *Piper* is unknown. Sri Lanka hosts three endemic *Piper* species, *P. zeylanicum, P. trineuron* and *P. walkeri,* but the piperine content of these species has never been measured. We generated a chromosome-level, haplotype-resolved assembly of tetraploid *P. nigrum* and draft genomes of all three endemics and compared piperine pathway genes at allelic resolution. *Piper zeylanicum* and *P. nigrum* carry several piperine synthase paralogs, including the PnBAHD70 lineage, which accounts for 60–73% of piperine synthase transcripts across tissues in *P. nigrum*. The other two endemics produce no piperine, and their genomes diverged in different ways: *P. trineuron* retains intact pathway genes but produces cubebin and related lignans instead, whereas *P. walkeri* lacks the PnBAHD70 lineage, carries disrupted copies of all four pathway genes alongside intact ones, and accumulates pipoxide derivatives. These results suggest that piperamide synthases are the ancestral route to low-level piperine and specialized piperine synthases arose in a subset of lineages.

**Significance:** The piperine biosynthetic pathway has so far been characterized in only a few *Piper* species, and little is known about the evolutionary history and conservation of the underlying genes across the genus. We present an improved reference genome for *P. nigrum* and draft genome assemblies for three endemic Sri Lankan *Piper* species, two of which are closely related to *P. nigrum*. Using haplotype-resolved comparative genomic analyses, we characterize inter- and intraspecific allelic variation of genes involved in the piperine biosynthetic pathway and identify disruptions in this pathway in two of the Sri Lankan endemic species. Transcriptomic analyses show that multiple paralogs of piperine pathway genes are expressed in *P. nigrum*, with pronounced tissue specificity. These findings provide insights into the evolution and regulation of specialized metabolism in *Piper* and establish genomic resources for comparative and evolutionary studies.

## Introduction

Specialized metabolisms in plants are characterized by extraordinary chemical diversity, driven by the evolutionary diversification of biosynthetic pathways. Gene duplication, followed by subfunctionalization, neofunctionalization, or gene loss, plays a central role in this process, enabling the retention of ancestral enzymatic functions while also opening up opportunities for the evolution of novel catalytic features and substrate specificities (Pichersky and Lewinsohn 2011, Moghe and Last 2015, Alger and Edger 2020, Fernie et al. 2024, Ji et al. 2024). Duplicated genes may also undergo pseudogenization or differential retention, contributing to variation in metabolic capabilities among closely related species (Moghe and Last 2015, Birchler and Yang 2022). Reconstruction of these processes remains challenging, particularly in polyploid species, where highly similar allelic and paralogous sequences complicate the identification of individual gene copies.

An example of metabolic specialization in plants is black pepper, *Piper nigrum* L., which is the flagship crop of the species-rich genus *Piper* L. It is valued globally due to its production of piperine, a specialized alkaloid responsible for its characteristic pungency and potential involvement in defense against herbivores (Haq et al. 2021, Duan et al. 2022, Zou et al. 2024). Generally, the diversity of *Piper* has engendered broad ethnobotanical and commercial interest: many species are economically important spices, condiments, and sources of putative medicinal compounds such as amides, alkaloids, phenylpropanoids, and others (Parmar et al. 1997, Salehi et al. 2019, Biswas et al. 2022).

Although substantial progress has been made in elucidating piperine biosynthesis in the single species *P. nigrum*, the evolutionary diversification of the underlying biosynthetic genes across the genus remains poorly understood. Therefore, genomic research in *Piper* is lagging its economic and pharmacological importance, with only two modern reference genomes published to date: the chromosome-level reference genome of *P. nigrum* (Hu et al. 2019) and *P. sarmentosum* Roxb. (Luo et al. 2026). Additionally, a draft genome of *P. longum* L. has been published at the contig level, but is highly fragmented (Mathew and Valsalan, 2024). These represent the only *Piper* species in which piperine synthase genes have been investigated, leaving the diversity and evolution of this gene family and other genes involved in the biosynthetic pathway largely unexplored across the genus.

Recent phylogenomic studies have provided new perspectives on the evolutionary relationships in *Piper*, particularly highlighting the close relationship of Sri Lankan taxa to *P. nigrum* (Gopallawa et al. 2025, Metschina et al. 2025, Metschina et al. 2026), raising the possibility that *P. nigrum* originated in Sri Lanka, from which at an early date its cultivation spread to the Western Ghats, where it was first encountered by Europeans. Despite their evolutionary significance, endemic Sri Lankan *Piper* species have received comparatively little attention in evolutionary and phytochemical research, whereas *P. nigrum* has been extensively studied for its major alkaloid piperine and related secondary metabolites. Given the close evolutionary relationship between some of the Sri Lankan endemics and *P. nigrum* (Gopallawa et al. 2025, Metschina et al. 2026), it is plausible that these species may possess comparable or even novel alkaloid profiles. However, systematic studies quantifying piperine content or characterizing biosynthetic pathways in these taxa have not been carried out.

To understand the genomic basis of potential differences in their specialized metabolism requires consideration of their cytogenetic characteristics and genome size variation. *Piper nigrum*, *P. trineuron* and *P. walkeri* have a reported chromosome number of 2n = 52, and their estimated genome sizes (1C, based on Metschina et al. 2026) are approximately 0.86 Gb, 0.84 Gb, and 0.67 Gb, respectively. So far, no chromosome numbers for *P. zeylanicum* have been reported, but the estimated genome size is 1C = 1.26 Gb.

In this study, we asked (i) whether the genetic basis of piperine biosynthesis in black pepper is shared by some of its closest relatives; (ii) whether variation in the copy number and structural integrity of pathway genes explains the presence or absence of piperine among species; and (iii) whether, in species lacking piperine, the pathway has been altered due to a loss of gene function and redirected towards the production of other compounds.

To address this, we present a high-quality chromosome-level assembly of *P. nigrum* as an alternative to the currently available reference genome from Hu et. al (2019), alongside three newly generated draft genomes of the Sri Lankan endemic species *P. zeylanicum* Miq., *P. trineuron* Miq. and *P. walkeri* Miq., the first two closely related to *P. nigrum* and the last a member of a different *Piper* clade. Combining these genomic resources with biochemical profiling, we compared the genes of the proposed piperine biosynthetic pathway across the four species to investigate the genetic basis of piperine biosynthesis and its variation among close relatives.

## Results

PacBio HiFi long-read sequencing generated a total yield of 141.3 Gb for *P. nigrum*, 182.49 Gb for *P. zeylanicum*, 95.8 Gb for *P. trineuron*, and 104.6 Gb for *P. walkeri*, corresponding to genome coverages of approximately 168×, 145×, 117×, and 160×, respectively, based on flow-cytometric genome size estimates mentioned above. The genome sizes of the generated assemblies ranged from 634.9 Mb in *P. walkeri* to 1,317.5 Mb in *P. zeylanicum* and were in agreement with previous genome size estimates (Metschina et al. 2026). *Piper nigrum* and *P. walkeri* had high assembly contiguity, whereas the *P. trineuron* and *P. zeylanicum* assembly are fragmented, with N50 values ranging from 4 to 26 Mb. BUSCO completeness was high, reaching 98.5% in *P. nigrum*, *P. walkeri* and *P. zeylanicum* and 96.6% in *P. trineuron*. Notably, *P. zeylanicum* exhibited a substantially higher proportion of duplicated BUSCOs (81.6%) than the other three species (24.2–27.5%), possibly reflecting a higher ploidy level. Genome annotation using BRAKER3 identified between 31,995 and 39,341 protein-coding genes in *P. nigrum*, *P. trineuron*, and *P. walkeri*, whereas 65,870 genes were predicted in *P. zeylanicum*. Detailed assembly and annotation statistics are provided in Supplementary Data S1.

Synteny analysis of the *P. nigrum* assembly identified 614 syntenic blocks comprising 22205 anchor gene pairs, which link most of the 26 pseudochromosomes in pairs (Fig. 1a), resulting in eleven homologous chromosome pairs in this tetraploid genome. The remaining four chromosomes exhibited a more complex syntenic pattern, with both chromosomes 1 and 23 sharing syntenic blocks with chromosomes 2 and 14. Regions without links coincided with high repeat and low gene density (Fig. 1c, d). Detailed results of the pairwise synteny analyses are provided in Supplementary Data S1.

**Fig. 1.**
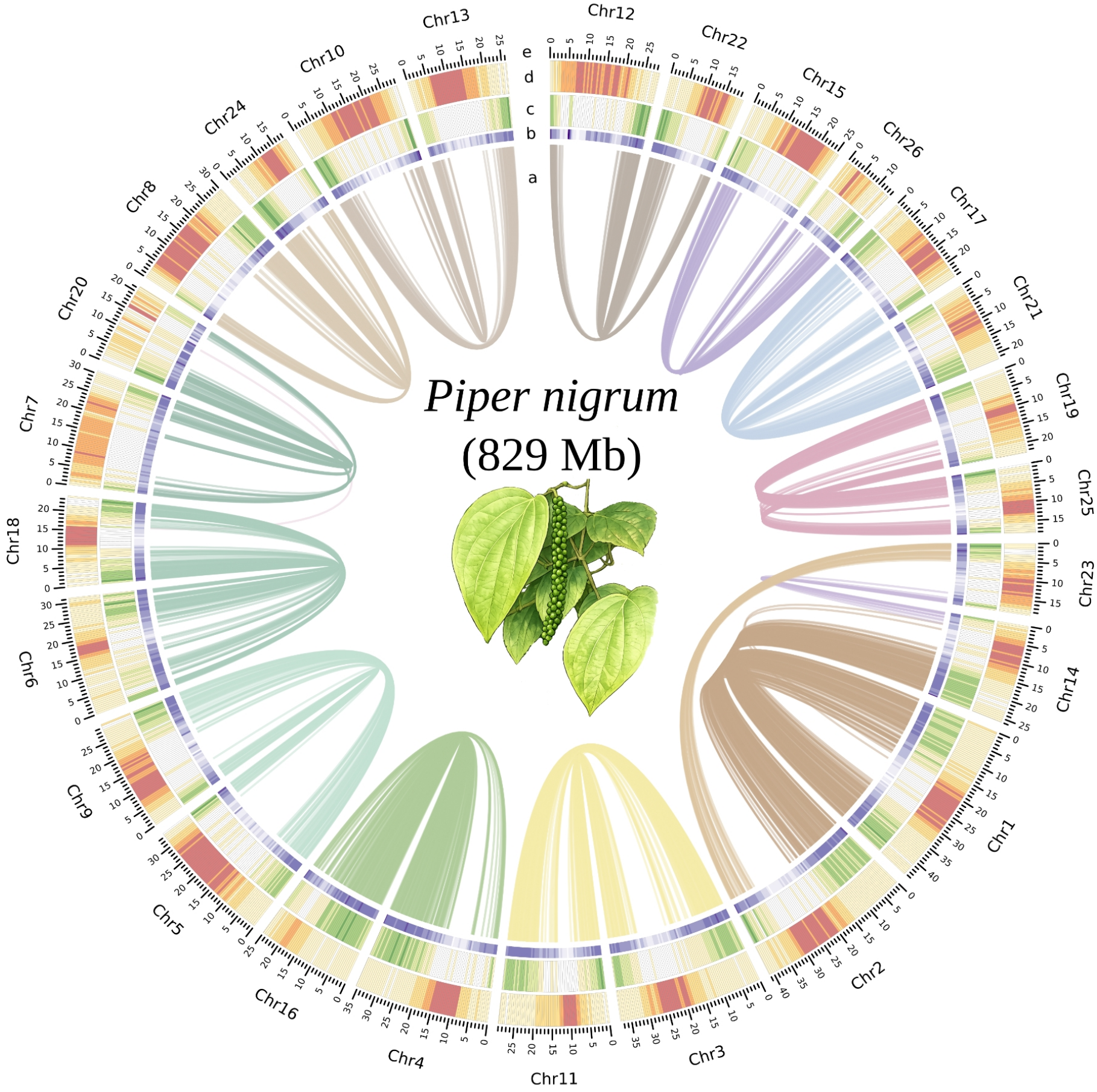
Genome of *Piper nigrum* L. (829 Mb). Links (a) connecting syntenic anchor gene pairs, which identify homeologous chromosomes; (b) GC content; (c) gene density, and (d) repeat density (all in 500kb windows) across the 26 chromosomes; (e) chromosome scale in Mb.

### Identification and copy number variation of genes involved in the biosynthetic pathway of piperine across *Piper* species

Based on the findings of Schnabel et al. (2021a), we focused on four genes encoding enzymes associated with piperine biosynthesis: piperic acid synthase (CYP719A37), piperoyl-CoA ligase, piperamide synthase, and piperine synthase, with particular emphasis on the last. To investigate the evolutionary conservation and diversification of the pathway among *Piper* species, we identified homologs of these genes and assessed their copy number variation, chromosomal location, and structural integrity at the haplotype level (Fig. 2).

**Figure 2.**
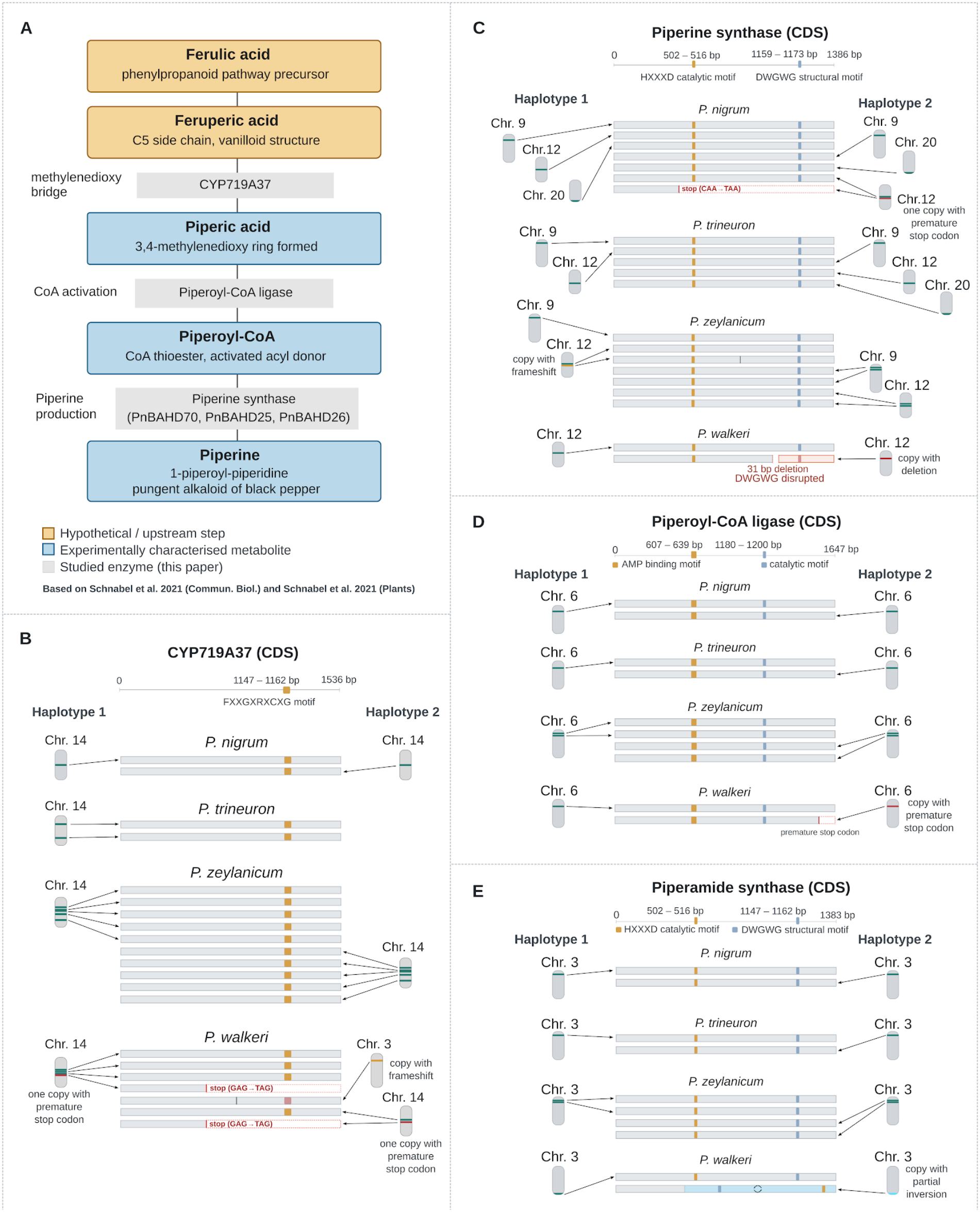
Piperine biosynthetic pathway and comparative analysis of identified candidate genes in four *Piper* species. Top left: proposed biosynthetic pathway leading from ferulic acid to piperine (Schnabel et al. 2021a). Experimentally characterized metabolites are outlined in green, enzymes investigated in this study are highlighted in orange and hypothetical upstream steps are shown in grey. Right and bottom left: genomic distribution and structural variation of candidate biosynthetic genes (CYP719A37, piperine synthase, piperoyl-CoA ligase, and piperamide synthase) in *P. nigrum*, *P. trineuron*, *P. zeylanicum* and *P. walkeri*. Gene copies with highlighted conserved motifs, structural variants and inversions are shown for each haplotype.

### Piperine synthase

Piperine synthase copy number differs significantly among the four species, from seven copies in *P. nigrum* and *P. zeylanicum* to a single gene in *P. walkeri* (Fig. 2). In *P. nigrum*, we identified seven piperine synthase copies in the two haplotypes. In haplotype 1, three copies were detected, located on chromosomes 9, 12 and 20. In haplotype 2, four copies were identified, including two copies located on chromosome 12, one of which contained a mutation introducing a premature stop codon. In *P. zeylanicum*, seven copies were recovered on chromosomes 9 and 12, one of which contained a 1 bp insertion, resulting in a frameshift mutation and disruption of the predicted coding sequence, suggesting that this may represent a non-functional copy.

In *P. trineuron*, five homologous copies of the piperine synthase were identified. Two copies were present in haplotype 1, whereas three copies were found in haplotype 2. In contrast, *P. walkeri* carries a single piperine synthase gene, with one allele per haplotype. One allele contains a 31 bp deletion in the coding region in one of the copies, resulting in a frameshift mutation and premature disruption of the open reading frame, whereas the other haplotype contained an intact open reading frame consistent with a putatively functional enzyme. Electropherograms (Supplementary Data, S2) obtained from sequencing this locus showed a dominant sequence corresponding to the intact, putatively functional allele. Importantly, secondary peaks consistent with the variant containing the 31 bp deletion were also detected at lower intensity across the affected region, confirming the co-occurrence of both alleles in the sampled individual. Both alleles were supported by mean read-coverage of ∼55×. Thus, *P. nigrum*, *P. zeylanicum* and *P. trineuron* each carry several piperine synthase loci, whereas *P. walkeri* carries a single gene, with one of the two alleles disrupted.

All intact piperine synthase sequences in the four species contained the HXXXD catalytic motif and the DWGWG variant of the DFGWG motif (Fig. 2). Disrupted reading frames occurred only outside the main PnBAHD70 lineage including three locations: a premature stop codon in a chromosome 12 sequence of *P. nigrum*, a frameshift in a chromosome 12 sequence of *P. zeylanicum*, and the 31 bp deletion in one *P. walkeri* allele, which removed the DWGWG motif.

In the four *Piper* species, the piperine synthase gene tree resolved three lineages corresponding to the loci described by Yadav et al. (2025), namely PnBAHD70 on chromosome 9, PnBAHD26 on chromosomes 12 and 20, and PnBAHD25 on chromosome 12 (Fig. 3). Each lineage contained sequences from at least two of *P. nigrum*, *P. zeylanicum* and *P. trineuron*, indicating that the duplications predate the divergence of these species. Species differed in which lineages they retained: *P. zeylanicum* lacked PnBAHD25, *P. nigrum* retained only the chromosome 20 member of PnBAHD26, and *P. trineuron* carried members of all three. PnBAHD70 was represented by three sequences in *P. zeylanicum*, one locus in *P. nigrum* and one sequence in *P. trineuron*. The two *P. walkeri* sequences fell outside all three lineages.

**Figure 3.**
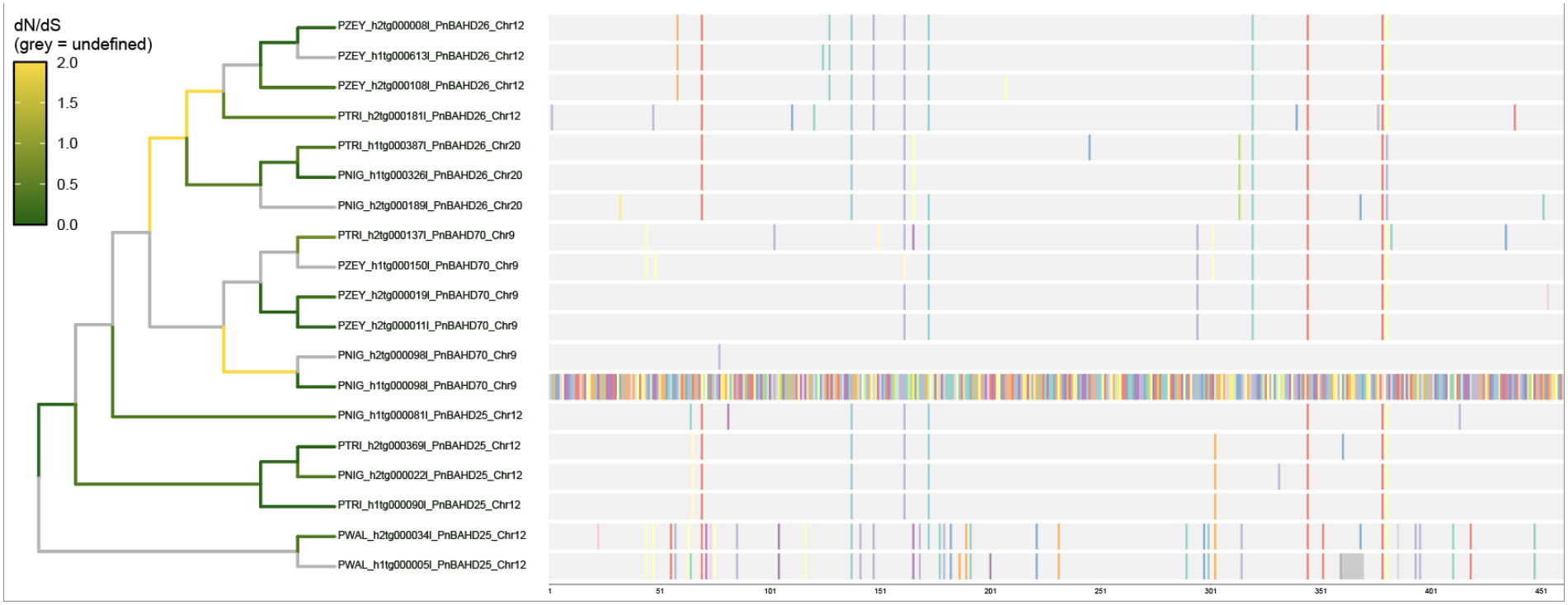
Phylogenetic relationships and amino acid variation among piperine synthase homologs. Left: gene tree showing phylogenetic relationships of piperine synthase homologs from *P. nigrum* (PNIG), *P. trineuron* (PTRI), *P. zeylanicum* (PZEY) and *P. walkeri* (PWAL). Branch colors represent branch specific dN/dS values obtained from PAML under the free-ratio model, ranging from 0 (purifying selection, green) to 2 (accelerated amino acid evolution, yellow); grey branches indicate undefined dN/dS estimates. Right: amino acid polymorphisms in aligned protein sequences. Vertical colored lines represent non-synonymous mutations relative to the main piperine copy. Positions in light grey are conserved, positions in dark grey are deletions. The x-axis indicates protein sequence length.

Comparative analysis of the identified piperine synthase homologs revealed sequence variation among gene copies in and between species including both synonymous and non-synonymous substitutions and structural alterations such as premature stop codons and deletions affecting the coding sequence. Branch specific dN/dS ratios estimated by CODEML revealed that most branches on the gene tree had dN/dS values below 1 (Fig. 3), indicating that most piperine synthase homologs are evolving under purifying selection. Three internal branches showed elevated ratios and were tested for evidence of episodic positive selection using the branch-site model implemented in CODEML. None of the three comparisons provided significant evidence for positive selection. Ancestral and internal branches leading to the clade containing the two homologous piperine synthase gene copies of *P. nigrum* on chromosome 9 display elevated dN/dS values, indicating directional selection for these copies. Both amino acid sequences of *P. walkeri* showed higher proportions of non-synonymous substitutions compared to the reference (PNIG_h1_Chr9), whereas most copies in *P. nigrum,* and *P. trineuron,* and *P. zeylanicum* show similar patterns of non-synonymous substitutions compared to the reference sequence.

The PnBAHD70 locus, for which the lineage had elevated dN/dS in *P. nigrum*, also dominated piperine synthase expression. All three piperine synthase loci were expressed in berries, leaves and spikes (Fig. 4), but the chromosome 9 locus (PnBAHD70; both alleles combined) consistently accounted for the majority of transcripts: approximately 60.0% in berries, 73.1% in leaves and 66.7% in spikes. The loci on chromosomes 12 and 20 together contributed the remaining 27–40%. In PnBAHD70, allele 1 accounted for 54.9% of leaf transcripts, although alleles this similar cannot be reliably separated by read mapping.

**Figure 4.**
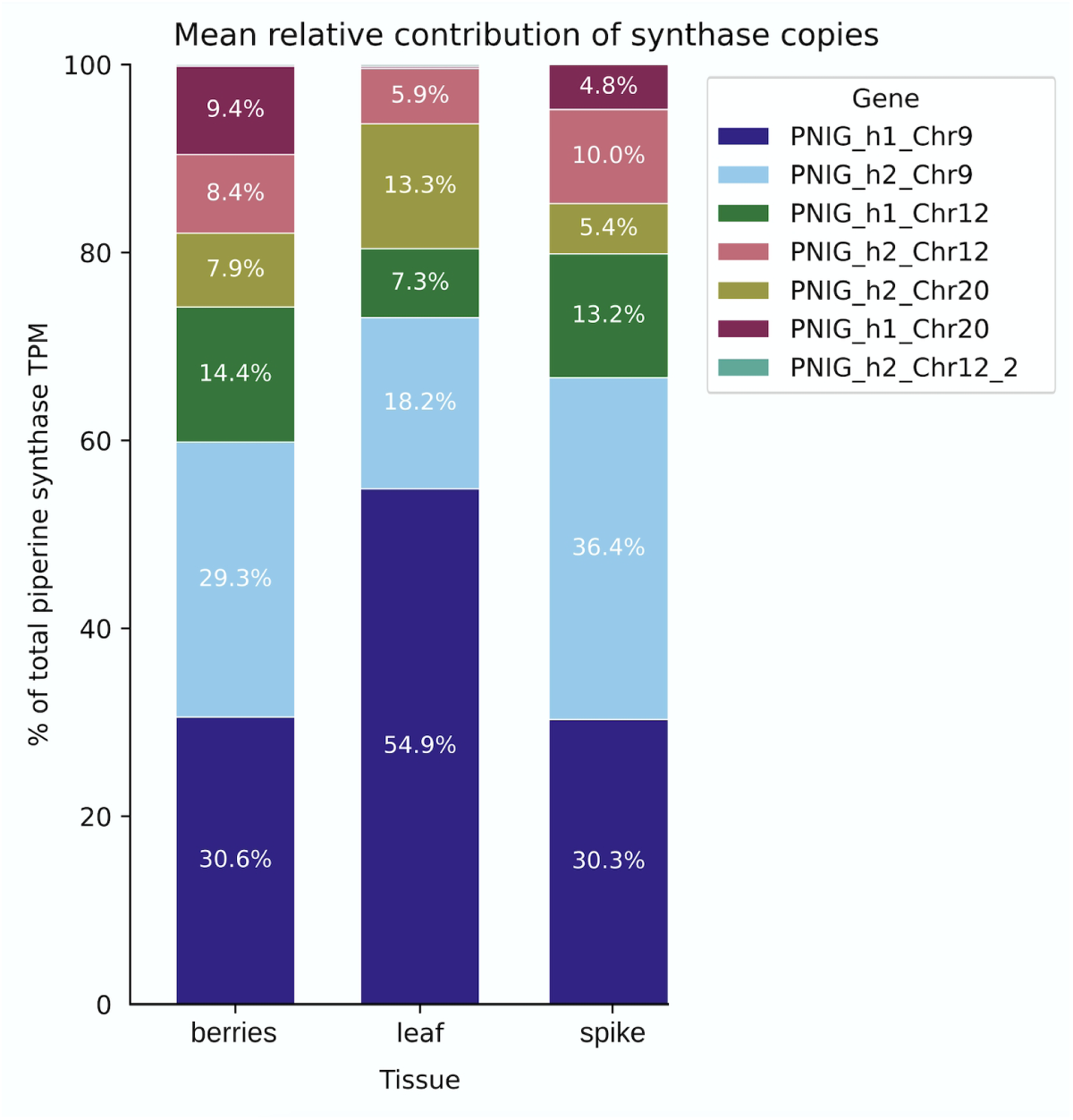
Relative contribution of piperine synthase gene copies to total transcript abundance in different tissues. Stacked bar plots show the contribution (in percentages) of individual piperine synthase gene copies in *P. nigrum* to the total piperine synthase expression (in TPM) in berries, leaf, and spikes. Colored segments represent distinct piperine synthase gene copies, and values in the bars indicate the relative contribution (% of total TPM) of each gene to the total piperine synthase transcript abundance in the respective tissue.

### Piperamide synthase

In contrast to piperine synthase, we identified a single copy of the piperamide synthase gene per haplotype in *P. nigrum*, *P. trineuron* and *P. walkeri*, indicating a conserved gene copy number in these genomes. In *P. zeylanicum,* two putatively functional copies were identified per haplotype, possibly indicating a higher ploidy level. In *P. nigrum, P. trineuron,* and *P. zeylanicum,* the identified copies exhibited intact open reading frames in both haplotypes, whereas in *P. walkeri* one allele carried an inversion of approximately 915 bp in the coding region. HiFi reads covered both alleles across their full length, including the inverted region (inverted allele 49.7×, intact allele 42.7×), indicating that the inversion is not an assembly artifact.

### Piperoyl-CoA ligase

For the piperoyl-CoA ligase, we identified two copies, again one per haplotype in three species and two per haplotype in *P. zeylanicum*. Again, the second haplotype of *P. walkeri* showed a gene variant, which is truncated and 102bp shorter than the 1647bp copy observed in all other haplotypes and consistent with the previous patterns of haplotype divergence. The copies of *P. nigrum* of both haplotypes are identical in sequence, whereas the sequences of *P. trineuron* exhibit sequence divergence in 23 positions, 12 synonymous and 11 non-synonymous substitutions. In *P. zeylanicum*, two copies belonging to different haplotypes are identical, whereas the remaining two have 9 and 8 non-synonymous substitutions compared to the reference sequence.

### CYP719A37

We recovered copies of the CYP719A37 gene in all four species. In *P. zeylanicum*, ten copies were recovered, five per haplotype. In *P. walkeri*, also ten were identified, seven copies in one haplotype and three in the other, four identical copies on one contig collapsed to a single sequence (see Methods). Two corresponding copies, one from each haplotype had premature stop codons, and one copy a frameshift-inducing insertion. In *P. trineuron*, three copies were present in one haplotype only, two copies had no sequence variation, which we therefore also collapsed. In *P. nigrum*, we identified one copy per haplotype. All sequences were investigated using P450Atlas (Gront et al. 2025) and classified as members of the CYP719A subfamily (Supplementary Data, S3).

Across the four pathway genes, *P. zeylanicum* consistently carried more copies than the other species. *Piper walkeri* carried an intact and a disrupted allele of piperine synthase, piperamide synthase and piperoyl-CoA ligase, and disrupted CYP719A37 copies in both haplotypes.

### Phytochemical analyses

HPLC analyses of methanolic berry extracts detected piperine in *P. nigrum* and *P. zeylanicum,* for which chromatograms showed a prominent peak matching the retention time (approx. 8.5 min) and UV spectrum of the piperine standard (Supplementary Data S4, Fig. S1). No corresponding peak was detected in *P. trineuron* or *P. walkeri* under the conditions tested. Instead, chromatographic separation of the crude *P. trineuron* extract yielded three compounds that were further analyzed by 1D and 2D NMR and mass spectrometry. We identified cubebin (**1**) and its derivatives dihydrocubebin (**2**) and hinokinin (**3**) (Fig. S2). The *P*. *walkeri* extract yielded benzoic acid (**4**) and an unstable compound (**5**) that degraded during NMR analyses in methanol (Fig. S2). Its decomposition product indicated the presence of an oxidized cyclohexene moiety (**6**) known from pipoxide-derivatives (Ma & Han, 1993). Piperine therefore accumulates in two of the four species, whereas *P. trineuron* and *P. walkeri* accumulate lignans and pipoxide derivatives, respectively.

## Discussion

Piperine biosynthesis offers a rare opportunity to follow a specialized metabolic pathway across close relatives that differ in whether they produce the key compound. Comparative analysis of genes involved in the piperine biosynthetic pathway in four *Piper* species revealed pronounced lineage-specific differences in gene copy number, sequence divergence, and structural integrity with possible implications for metabolite production. Comparing *P. nigrum* with all three related Sri Lankan endemic *Piper* species, we find that the two pungent species share specialized piperine synthase gene copies, whereas the two species without piperine have departed from the pathway in different ways: *P. trineuron* retains the acyltransferase genes but presumably diverts the pathway to other products, and *P. walkeri* lacks the specialized genes and carries disrupted copies of pathway genes. We discuss each outcome in turn and what they suggest about how specialized piperine production evolved.

The piperine synthase gene family has evolved through early duplications followed by lineage-specific retention and loss. Its three lineages arose before *P. nigrum*, *P. zeylanicum*, and *P. trineuron* diverged, and each species has since retained a different subset (Fig. 3). Such turnover has been described as typical of specialized metabolism in general (Chae et al. 2014) and BAHD acyltransferases (Kruse et al. 2022). In this dynamic family, PnBAHD70, the lineage that includes the characterized piperine synthase, appears to be conserved as it is intact in every species that carries it. This suggests that PnBAHD70 has been maintained by selection, presumably for piperine production, whereas its homologs have diverged or decayed. The absence of all three lineages from *P. walkeri* further suggests that the family expanded only after this lineage diverged, implying that specialized piperine synthases may be confined to the clade containing black pepper and its closest Sri Lankan relatives. The replacement of the canonical DFGWG motif with DWGWG in the piperine synthase was first described in *P. nigrum* (Schnabel et al., 2021a) and observed only recently in *P. sarmentosum* (Luo et al., 2026). Our results corroborate these observations and extend them to *P. zeylanicum*, *P. trineuron* and *P. walkeri*, which raises the possibility that this motif change is widespread in *Piper.* Changes to a DMGWG motif have also been reported in *P. methysticum* G.Forst. (Babu et al. 2025). Also, the contrast in copy number between species suggests that gene duplication has played a significant role in shaping the piperine biosynthetic capacity in some *Piper* species.

Analysis of expression data supports a central role for PnBAHD70 in piperine biosynthesis. In *P. nigrum*, this locus accounted for most piperine synthase transcripts in all three tissues examined (Fig. 4), in agreement with Yadav et al. (2025). The secondary contributors, PnBAHD25 and PnBAHD26, correspond to the remaining copies identified here. Among the two copies on chromosome 9, PNIG_h1_Chr9 (identical to that identified in Schnabel et al. 2021a, GenBank-ID MW354956.1) showed stronger expression in leaves compared to the other copies, where it contributed to more than half of all piperine synthase transcripts. In contrast, the PNIG_h1_Chr20 copy is not transcribed in leaves and therefore inactive. Although copies on chromosomes 12 and 20 contribute less to overall piperine production, they remain transcriptionally active and may function under different environmental or developmental conditions, which has been demonstrated by Kruse et al. (2022). They showed that expression patterns of the BAHD acyltransferase family frequently diverge following gene duplication, indicating that regulatory changes can play a major role in the functional diversification of paralogous genes and may promote both subfunctionalization and neofunctionalization. Differences in expression observed among duplicated BAHD copies in *P. nigrum* are consistent with these findings, with expression being partitioned among retained paralogs (Lynch and Force 2000; Li et al. 2005; Sun et al. 2024).

Molecular evolutionary analysis additionally revealed that the lineage giving rise to the two dominant piperine synthase copies in *P. nigrum* experienced elevated dN/dS on ancestral and internal branches (Fig. 3), consistent with either relaxed purifying selection or directional selection following duplication. Although branch-site tests did not reach significance, precluding a formal inference of positive selection, the elevated ω on the ancestral branch suggests that the functional divergence of these copies was associated with a transient reduction in selective constraint, a pattern consistent with the early stages of neofunctionalization. Combined with dN/dS values below 1 across the broader gene family, these results indicate that purifying selection has been the dominant force maintaining structural and functional integrity of piperine synthase copies.

The HPLC analyses revealed that among the four species investigated, only *P*. *nigrum* and *P. zeylanicum* exhibited a prominent peak that corresponded to the piperine standard and showed a matching absorbance spectrum (Supplementary Data, S4). Our results show that *P. zeylanicum* has three copies belonging to the PnBAHD70 clade, which could potentially contribute to increased piperine biosynthetic capacity compared to *P. nigrum*. Whether this translates into higher piperine accumulation remains unknown and will require further testing. *Piper zeylanicum* shows that the specialized piperine synthase lineage, and piperine production with it, did not arise through domestication. This wild, pungent species accumulates piperine, so both the specialized piperine synthase lineage and piperine production predate the cultivation of black pepper. *Piper zeylanicum* also lacks the PnBAHD25 lineage, indicating that this homolog is dispensable for piperine production. Quantifying piperine in its berries and the expression of its PnBAHD70 copies would test this. Conversely, *P. trineuron* carries an intact PnBAHD70 yet produces no piperine, showing that carrying this lineage alone is not sufficient for piperine production.

Previous studies quantifying the piperine content in different plant tissues of *P. nigrum* and *P. longum* have shown, that the majority of piperine is accumulated in spikes and berries, while low or non-detectable concentrations are observed in leafs, stems and roots (Hu et al. 2019, Schnabel et al. 2021a, Prasad et al 2025, Davis et al. 2026). Piperine has also been detected in several other *Piper* species, albeit at consistently lower concentrations than in *P. nigrum*. Luo et al. (2026) reported the absence of piperine synthase genes in *P. sarmentosum* and identifying only piperamide synthases, most likely explaining these low piperine concentrations observed in this species. We therefore hypothesize that specialized piperine synthases evolved from ancestral piperamide synthases, which may be more widely distributed throughout the genus and because of their relaxed substrate specificity (Schnabel et al. 2021a) retain the capacity to produce piperine at low levels. Additional taxonomic sampling and functional characterization of these enzymes across *Piper* will be required to test this. Attention should also be focused on Nigerian black pepper, *P. guineense* Schumach. & Thonn., and in more detail on long pepper, *P. longum*, which are cultivated and their fruits used in the same way as *P. nigrum* as a spice and also for medicinal purposes.

We observed notable asymmetry between haplotypes of our accession of *P. walkeri*, whereby all key genes of the piperine biosynthetic pathway appear to be intact in terms of sequence length and structural integrity in one haplotype, but are truncated or disrupted in the other. Both frameshift-inducing deletions resulting in reduced coding sequence lengths and inversions in the second haplotype suggest that these copies are likely non-functional. Examples of allopolyploid plants in which this phenomenon has been observed, include *Zea mays, Arabidopsis, Brassica* and others (Thomas et al. 2006; Woodhouse et al. 2010; Schnable et al. 2011, Cheng et al. 2012). Duplicated genes arising from WGD are not retained equally among subgenomes but instead, one set of homoeologs is preserved preferentially while the other undergoes biased fractionation, which often involves gene loss, truncation, and silencing. This process can lead to subgenome dominance, where one contributes disproportionately to gene expression and phenotype, while the other accumulates deleterious mutations and pseudogenes (Bird et al. 2018; Alger and Edger 2020; Wang et al. 2022). However, in the absence of functional validation, we cannot exclude that factors such as low expression levels, possible alternative biosynthetic pathways and differences in developmental stages of berries also contribute to the lack of detectable piperine in *P. walkeri*.

Our analysis of CYP719A37 indicated potential assembly artifacts in *P. walkeri* (and *P. trineuron*), in which multiple apparent copies of the gene were identified, including several that showed no sequence variation. The presence of four identical copies on the same pseudochromosome in *P. walkeri* unlikely reflects true biological duplication, as recently duplicated paralogs typically accumulate at least some sequence divergence (Lynch and Conery, 2000). Instead, this pattern is likely reflective of a potential assembly artifact, possibly misassembly or unresolved repetitive regions, which are known challenges in plant genome assembly, particularly in gene families with high sequence similarity (Michael and VanBuren, 2020). Therefore, we collapsed the sequences of the additional copies and interpreted these results with caution and considered them likely to reflect redundancy introduced during the assembly process.

In *P. walkeri*, HPLC analyses also did not reveal piperine in berry samples, but two compounds were identified as benzoic acid and pipoxide derivatives, known from *Piper polysyphonum* C. DC (Ma and Han 1993), a Southeast Asian species, morphologically like *P. walkeri*. When considered in conjunction with the genomic data, this observation may indicate that the single putative piperine synthase homolog identified in this species is not functionally equivalent to the characterized piperine synthase in *P. nigrum* or its expression may be limited. Notably, sequence divergence could affect structural features important for catalytic activity or substrate binding.

Because its piperine synthase genes including PnBAHD70 remain intact, the absence of piperine from *P. trineuron* points to a blockage of the metabolic pathway upstream of the acyltransferase step. Instead, *P. trineuron* accumulates cubebin (1) and its derivatives dihydrocubebin (2) and hinokinin (3), lignans also characteristic of *Piper cubeba* L.f. (Badheka et al. 1987). These findings may be an indication that the (hypothetical) piperine biosynthetic pathway may not proceed beyond ferulic acid in this species. In particular, the formation of feruperic acid, which requires elongation of the aliphatic carbon side chain, may be absent or strongly reduced. Instead, the metabolic pathway is most likely redirected towards lignane biosynthesis, resulting in the accumulation of cubebin (**1**) and its derivatives (**2** and **3**) rather than piperine (Fig. 5). Lv et al. (2024) proposed that the precursor of the C5 side chain scaffold is not feruloyl-CoA, but rather 3,4-methylenedioxycinnamoyl-CoA. However, they could not demonstrate this because the carbon chain elongation to 3,4-methylenedioxycinnamoyldiketide-CoA was not catalyzed by feruloyldiketide-CoA synthase (FDS). Schnabel et al. (2021b) proved experimentally that CYP719A37 possesses a strict substrate specificity for feruperic acid, but also showed that already minor differences in amino acid sequence can have an effect on substrate specificity. Based on these findings, we assume that in *P. trineuron* the cyclization, like CYP719A37, preferentially occurs from ferulic acid to 3,4-methylenedioxycinnamic acid and via 4CL3 to 3,4-methylenedioxycinnamoyl-CoA. After this, carbon chain elongation does not occur, and no 3,4-methylenedioxycinnamoyldiketide-CoA is formed (Fig. 5). Instead, the formation of cubebin (**1**) and cubebin derivatives (**2** and **3**) is catalyzed by dimerization of 3,4-methylenedioxycinnamoyl-CoA. This leads us to believe that the lack of detectable piperine in *P. trineuron* is a result of limited substrate availability for the piperine biosynthetic pathway, rather than being caused by loss of function in genes responsible for piperine biosynthesis.

**Figure 5.**
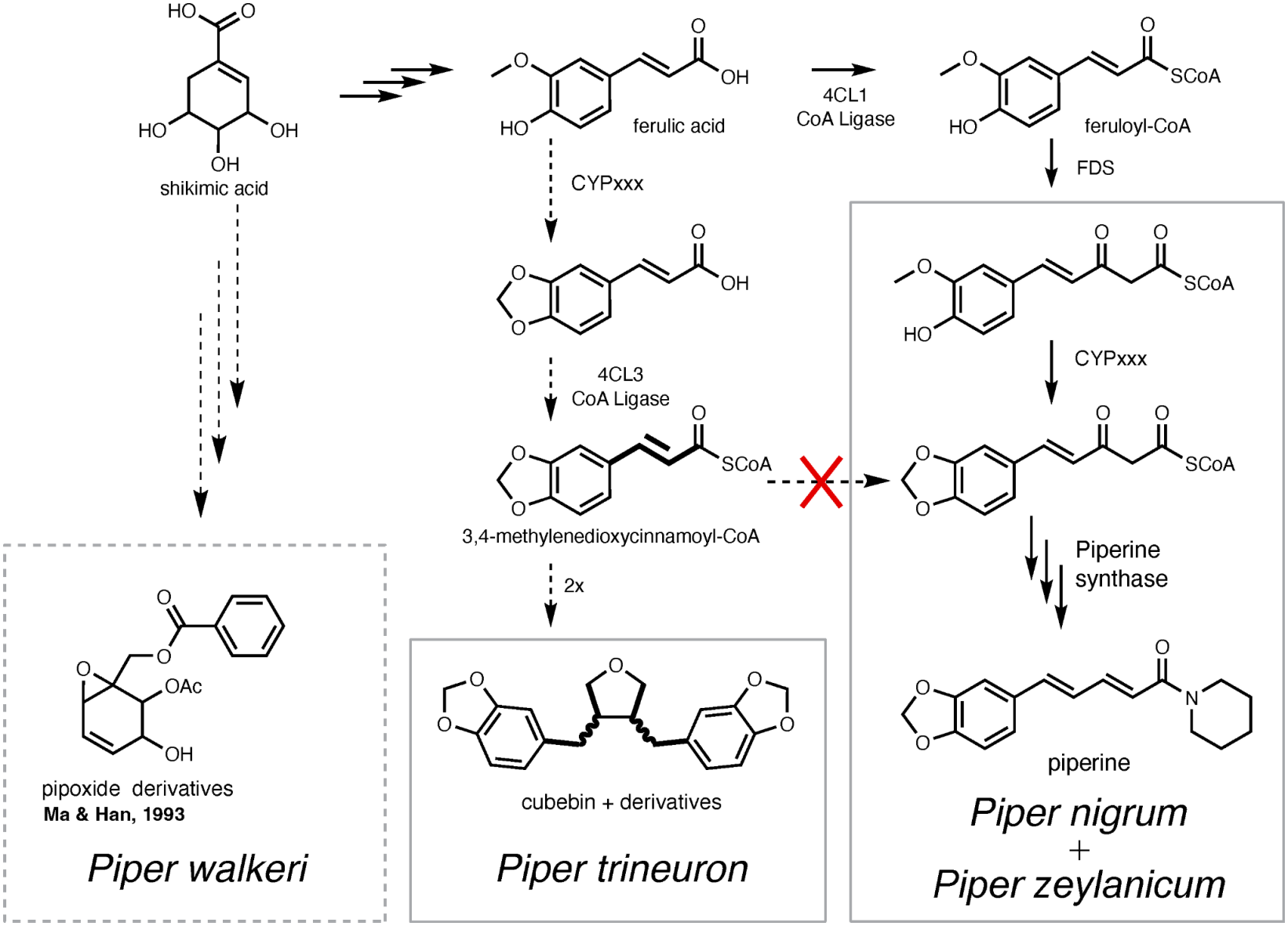
Illustration of putative deviations in the piperine biosynthetic pathway of four *Piper* species based on identified compounds in this study. Boxes show the major berry compounds identified in this study by HPLC, NMR and MS: piperine in *P. nigrum* and *P. zeylanicum*, cubebin and its derivatives in *P. trineuron*, and pipoxide derivatives in *P. walkeri* (dashed box: structure partly resolved and assigned by comparison with Ma and Han 1993). Solid arrows show biosynthetic steps characterized in *P. nigrum* [Schnabel et al. 2021a, b; Lv et al. 2024]; multiple arrowheads indicate several steps. Dashed arrows show proposed routes not tested here: formation of 3,4-methylenedioxycinnamoyl-CoA and its dimerization to cubebin in *P. trineuron*, and pipoxide formation from the shikimate pathway in *P. walkeri*. The red cross marks the proposed block in side-chain elongation in *P. trineuron*. 4CL, 4-coumarate:CoA ligase; FDS, feruloyldiketide-CoA synthase; CYP, cytochrome P450. CYPxxx = uncharacterized cytochrome P450 oxidoreductase.

## Conclusions

In this study, we generated a substantially more contiguous and complete reference genome for *P. nigrum* than the previously published assembly (Hu et al., 2019), together with draft genome assemblies for two endemic Sri Lankan *Piper* species. Comparative genomic analyses revealed that piperine synthase, which catalyzes the final step of piperine biosynthesis, is encoded by multiple paralogs rather than a single-copy gene. Furthermore, our transcriptomic evidence demonstrates pronounced tissue-specific expression patterns among these paralogs, suggesting functional diversification and differential regulatory control in the genes involved in the biosynthetic pathway of piperine. Our analyses also provide additional sequence information for several putative piperine synthase gene copies and others potentially involved in the biosynthetic pathway, advancing our understanding of piperine production to the allelic level.

Our results also provide evidence that the absence of piperine in *P. trineuron* is not primarily caused by the loss or dysfunction of genes involved in the piperine biosynthetic pathway. Although the pathway genes appear structurally intact, our findings suggest a limitation in substrate availability at an early stage of the pathway. In contrast, functional degradation of genes seems to affect the biosynthetic capacity in *P. walkeri*.

These genomic resources provide a valuable foundation for future studies on the evolution, regulation, and metabolic research on piperine biosynthesis in *Piper* species.

## Materials and methods

### Plant material and DNA sequencing

Plant material for *P. nigrum* was obtained from the Botanical Garden of the University of Vienna (Austria, IPN No. LK-0-WU-0014181). Plant material of *P. walkeri*, *P. trineuron* and *P. zeylanicum* was collected from wild populations in Sri Lanka, and voucher specimens (PDA00121323, PDA00121324 and PDA00121284) were deposited in the National Herbarium of Sri Lanka, Peradeniya. High-molecular-weight DNA was extracted from 2g of leaf material per sample, following the protocol “Isolation of genomic DNA from plants using the QIAGEN® Genomic-tip”, available from the Qiagen home page. DNA quality and quantity were assessed using NanoDrop (Thermo Fisher Scientific, Massachusetts, USA) and Qubit (Thermo Fisher Scientific, Massachusetts, USA). PacBio HiFi reads were sequenced by Novogene Co., Ltd. (Munich, Germany) using 4 Revio SMRT cells.

### Extraction and analyses of characteristic compounds

HPLC analyses were performed to assess the presence of piperine in methanolic berry extracts of *P. nigrum*, *P. zeylanicum*, *P. trineuron* and *P. walkeri*. Technical details for these analyses are provided in Supplementary Data S4. Mature, dried berries from the three *Piper* species were ground to a fine powder using a mortar and pestle, with intermittent cooling in liquid nitrogen to facilitate grinding. For each sample, 20 mg of powdered plant material was weighed into a microcentrifuge tube and extracted with 0.5 mL methanol. A piperine reference standard was prepared by dissolving 3.5 mg of piperine and piperic acid in 0.875 mL methanol. Plant samples were sonicated for 15 min to facilitate extraction of target compounds and then centrifuged (15 min; 14.000 × g) to pellet insoluble material. The supernatant was collected, and the remaining pellet was re-extracted with an additional 0.5 mL methanol. After a second sonication step, the extracts of each sample were pooled. Solvent was removed using a vacuum centrifuge. Dried extracts were reconstituted in methanol to normalized concentrations, vortexed thoroughly, and centrifuged for 15 min to remove particulate matter. The supernatants were transferred to HPLC vials and used for HPLC analysis. Extraction and identification of major compounds in *P. walkeri* and *P. trineuron* is explained in detail in Supplementary Data S4.

### Genome assembly and annotation

We used Hifiasm v0.25.0-r726 (Cheng et al. 2021) with PacBio HiFi reads for *de novo* genome assembly, generating a primary assembly and two haplotype level assemblies for each species. We used the “--hg-size” flag, specifying the estimated haploid genome size based on flow cytometry data from Metschina et al. (2026). To identify and remove organellar sequences, assembled contigs were mapped to the plastid (NC_034692.1) and mitochondrial (PV439855.1) reference genomes of *P. nigrum* using Minimap2 v2.31-r1302 (Li 2018) with the *-x asm5* preset. Contigs exhibiting >80% coverage by organelle sequences were excluded. This filtering was performed post-assembly to prevent removal of nuclear-integrated plastid (NUPT) and mitochondrial (NUMT) sequences. Genome completeness for primary assemblies was assessed with BUSCO v6.1.0 (Simão et al. 2015) using the *embryophyta_odb10* lineage. For *P. nigrum*, Hi-C sequence data from Hu et al. (2019) was mapped to the decontaminated primary assembly using BWA (Li and Durbin 2009) with the -5SP flag and sorted using SAMtools (Li et al. 2009) to generate contact information and YaHs v1.2.2 (Zhou et al. 2023) was used for scaffolding. Manual curation, correction of potential misassemblies, and quality assessment of the contact maps was performed using Juicebox v2.16 (Durand et al. 2016). Assembly consensus accuracy and completeness were evaluated using Merqury.FK v1.2 (Rhie et al. 2020) for primary and haplotype assemblies for all four species. Consensus quality values (QV), k-mer completeness, and copy-number spectra were used to assess assembly quality and can be found in Supplementary Data S1, Supplementary table S4.

Repeat masking and transposable element annotation were performed using EDTA v2.3 (Ou et al. 2019) with the --cds and --anno 1 flag, providing a protein file from the reference genome of *P. nigrum* from Hu et al. (2019). For gene annotation, we used RNAseq data produced by Schnabel et al. (2021a) from the same *P. nigrum* accession used here. RNAseq reads were trimmed with Trimmomatic v0.40 (Bolger et al. 2014), and these reads were aligned to the genome using STAR v2.7.11b (Dobin et al. 2013) with the flag “`--outSAMstrandField intronMotif”`. Genome annotation was carried out with BRAKER3 v3.0.8 (Gabriel et al. 2024), using the aligned RNAseq data and the *Viridiplantae.fa* protein set from OrthoDB (https://www.orthodb.org) as an external protein database. BUSCO completeness was again evaluated using protein mode with the *embryophyta_odb10* lineage.

### Synteny analysis and identification of homeologous chromosomes in *P. nigrum*

To investigate intragenomic synteny in *P. nigrum*, we used only the scaffolds corresponding to the 26 pseudochromosomes of the primary assembly, together with their BRAKER3 gene annotations (GFF3). Protein sequences extracted from these annotations were used as input for the synteny analysis and compared all-against-all with BLASTP, and hits were filtered by e-value (≤ 1 × 10⁻¹⁰) and retaining a maximum of five target sequences per query, excluding self-hits. Syntenic blocks were then inferred with JCVI v1.6.4 (Tang et al. 2024) and visualized with JBrowse 2 (Diesh et al. 2023). Chromosome pairs exhibiting extensive and reciprocal collinearity across large portions of their lengths were classified as putative homoeologous pseudo-chromosomes (Supplementary Data, S1). Genome-wide, interchromosomal synteny was visualized using Circos v0.69-8 (Krzywinski et al. 2009). JCVI anchor pairs were drawn as links between pseudochromosomes, and gene density, repeat density and GC content were calculated in 500 kb windows from the BRAKER3 annotation, the EDTA repeat annotation and the genome sequence, respectively, using BEDTools v2.31.1 (Quinlan and Hall 2010).

Contigs of the *P. zeylanicum*, *P. trineuron* and *P. walkeri* assemblies were assigned to *P. nigrum* chromosomes by whole-genome alignment with minimap2 of flanking genes, and these chromosome numbers are used to label gene copies throughout.

### Identification of genes in the proposed piperine biosynthetic pathway

To investigate putative genes involved in the piperine synthase pathway, we identified candidate sequences in the genomes of the four *Piper* species, using both haplotype assemblies per species produced by Hifiasm to maximize sequence recovery and capture allelic as well as haplotype-specific variation. Sequence similarity searches were performed using BLAST (Altschul et al. 1990), employing reference gene sequences for piperine synthase (MW354956.1), piperamide synthase (MW354957.1), piperoyl-CoA ligase (MN729603.1), and a cytochrome P450 oxidoreductase, named CYP719A37 (MT643912.1) as query sequences against all haplotypes using default parameters. Only the top hits were retained, aligned and manually inspected in AliView (Larsson 2014).

To assess the reliability of the identified gene copies and determine if each copy was independently supported by sequencing data, PacBio HiFi reads were mapped against a reference FASTA file containing all identified gene copies and their flanking regions of 10kb. Read alignments and coverage across individual gene copies + flanking regions were visually inspected using IGV (Robinson et al. 2011) to assess sequencing support for the identified gene duplications and identify potential assembly artefacts. In *P. walkeri*, four out of seven copies of the CYP719A37 gene showed no sequence variation and occurred on the same contig in one haplotype. A drop in coverage was observed in the region spanning these four copies and each of them was preceded by highly repetitive regions. Given the sequence identity, repetitive flanking regions, and reduced read coverage, these four copies were collapsed and treated as a single sequence. Additionally, to confirm that the putatively functional and non-functional piperine synthase alleles identified in *P. walkeri* were not assembly artefacts, we experimentally verified their presence by PCR amplification and sequencing using primers targeting the PnBAHD70 gene designed by Yadav et al. (2025).

### Functional validation of candidate genes: protein domains and catalytic motifs

To verify functional identity of retrieved genes we performed de novo functional annotation using eggNOG-mapper v2.1.15 (Cantalapiedra et al. 2021) and InterProScan (Jones et al. 2014). eggNOG-mapper was used to assign putative functions based on orthology, while InterProScan was employed to identify conserved protein domains, including Pfam domains, InterPro signatures, and conserved functional motifs. Additionally, P450 Atlas was used to assign identified candidate cytochrome P450 enzymes to gene subfamilies. The resulting annotations are summarized in Supplementary Data S3. To further investigate domain architecture, candidate sequences of the piperine and piperamide synthase were additionally manually inspected for BAHD acyltransferase features, including the characteristic, conserved HXXXD catalytic motif (Unno et al. 2007). In *P. nigrum*, the canonical DFGWG motif is known to be substituted by a DWGWG variant in piperine synthase (Schnabel et al. 2021a, Luo et al. 2026). Candidate sequences were therefore screened for both motif variants to determine if this substitution is restricted to *P. nigrum* or also occurs in other *Piper* species.

### Expression of piperine synthase copies in *Piper nigrum*

In *P. nigrum*, the relative tissue specific contribution of individual piperine synthase gene copies to piperine production was assessed with Salmon v1.10.3 (Patro et al. 2017), using RNAseq data from Schnabel et al. (2021a) from three biological replicates for each tissue type (berries, leaf, and spike). Transcript abundance for each gene copy was quantified as transcripts per million (TPM). These numbers were subsequently averaged across the three biological replicates for each tissue to estimate the mean relative contribution of each piperine synthase copy to overall expression.

### Tests for selection

A multiple sequence alignment file (MSA) of all translated piperine synthase copies was created using MAFFT v7.526 (Katoh and Standley 2013) with the --auto flag. Sequences with frameshifts or premature stop codons were trimmed to the intact reading frame, leaving 19 sequences. A maximum-likelihood gene tree was inferred from the codon alignment with IQTREE3 v3.1.2 (Wong et al. 2026) to create a gene tree using the GTR+I+G model selected as the best-fitting model by ModelFinder (Kalyaanamoorthy et al. 2017). Ratios of non-synonymous to synonymous substitution rates (dN/dS, ω) were estimated with CODEML in PAML v4.10.10 (Yang 2007), using the codon alignment and the maximum-likelihood tree. Branch-specific ω were estimated under the free-ratio model (model = 1), which was compared with the one-ratio model (M0) by a likelihood-ratio test (LRT). To test for episodic positive selection, we applied the branch-site test of positive selection (Zhang et al. 2005) to three foreground branches: the branch leading to PnBAHD70 in *P. nigrum* and the two internal branches leading to the PnBAHD26 clades on chromosomes 12 and 20. For each foreground branch, branch-site model A (model = 2, NSsites = 2, fix_omega = 0) was compared with the corresponding null model, in which ω₂ is fixed at 1 (fix_omega = 1, omega = 1), by an LRT. Twice the log-likelihood difference (2ΔlnL) was compared with a χ² distribution with one degree of freedom, which is conservative for this test (Zhang et al. 2005). P-values were adjusted for multiple testing using the Benjamini–Hochberg method to control the false discovery rate (FDR).

Log-likelihoods, parameter estimates and test statistics are given in Supplementary Table S5. Phylogenetic trees and sequence data were processed using the R packages ape and Biostrings, and visualized using ggplot2 and ggtree.

## Data availability

Raw sequence data used in this study have been deposited in the NCBI Sequence Read Archive (SRA) under BioProject PRJNA1142735. Genome assemblies, corresponding gene annotations and predicted protein sequences, as well as sequence alignments of genes involved in the piperine biosynthetic pathway, are publicly available through Zenodo (10.5281/zenodo.25191474).

## Acknowledgments

We gratefully acknowledge Prof. Tara D. Silva and Dr. Anushka Wickramasuriya (both University of Colombo) for their contributions to securing the grant that made this study possible. We extend our sincere thanks to the Sri Lankan Department of Forest Conservation (FD) and the Department of Wildlife Conservation (DWC) for issuing the necessary permits for the collection of plant material used in this project. Computational analyses were performed using the Life Science Compute Cluster (LiSC) at the University of Vienna. We are grateful to the MS Centre, Faculty of Chemistry, University of Vienna for recording the mass spectra. Finally, we acknowledge Novogene Co., Ltd. for providing library preparation and sequencing services.

## Supplementary Data

**Supplementary Data S1.** Assembly statistics and visualization of homeologous genomic regions

**Supplementary Data S2.** Electropherogram obtained from Sanger sequencing for the BAHD70 gene in *P. walkeri*. Observable polymorphism in the sequence of BAHD70 in *P. walkeri* at the region, where a deletion occurred in one copy.

**Supplementary Data S3.** Summarized results of eggNOG-mapper, InterProScan and P450Atlas.

**Supplementary Data S4**. Methods used for extraction and identification of major compounds in *P. walkeri* and *P. trineuron*.

