## Supplementary Data S1 for "Genomic insights into the evolution of gene families involved in piperine biosynthesis in *Piper nigrum* and three Sri Lankan endemic *Piper* species"

### Genome assembly and annotation

A summary of assembly statistics of the newly generated *P. nigrum* assembly (Fig. 1) and the previously published reference genome by Hu et al. (2019) is presented in Table S1 (below). Both assemblies have high BUSCO completeness, but our assembly exhibits a lower proportion of duplicated BUSCO genes and substantially improved contiguity at the contig level. In addition, our assembly has a lower proportion of assembly gaps, and the larger assembled genome size is also consistent with recent genome size estimates for *P. nigrum* (Metschina et al. 2026). The quality of the gene annotations is compared in Table S2. Our annotation contains fewer predicted proteins after retaining only the longest isoform but shows highly improved BUSCO completeness. The proportions of fragmented and missing BUSCO genes are substantially reduced, whereas the fraction of single-copy BUSCOs is increased and duplicated BUSCOs are decreased relative to that of Hu et al. (2019). Both assemblies exhibit a relatively high proportion of BUSCO genes containing internal stop codons, which is likely due to limitations of the Miniprot-based gene mapping approach. This method relies on protein-to-genome alignments and may produce gene models containing stop codons, as also mentioned in the BUSCO user guide. Therefore, this observation does not appear to be an indication of reduced assembly quality.

The genome sizes of *P. nigrum* (828.7 Mb), *P. trineuron* (810.3 Mb), and *P. walkeri* (634.9 Mb) were slightly smaller than their respective previously estimated genome sizes (Metschina et al. 2026), whereas the assembly of *P. zeylanicum* (1,317.5 Mb) was slightly larger.

Assembly contiguity varied considerably among species. The highest contig N50 was obtained for *P. nigrum* (26 Mb), followed by *P. walkeri* (21 Mb), *P. zeylanicum* (6 Mb), and *P. trineuron* (4 Mb). The *P. walkeri* assembly comprised the fewest contigs (147) after organellar contig removal, followed by *P. nigrum* (346) and *P. trineuron* (473), whereas the *P. zeylanicum* assembly was considerably more fragmented, comprising 2,499 contigs. Consistent with their high assembly contiguity, 50% of the assembled genome sequences of *P. nigrum* and *P. walkeri* were represented by only 12 and 11 contigs, respectively, compared with 53 in *P. trineuron* and 62 in *P. zeylanicum*.

Despite differences in assembly contiguity, high BUSCO completeness across all four species can be reported, with BUSCO scores ranging from 96.6% in *P. trineuron* to 98.5% in the remaining three species. The proportion of duplicated BUSCOs was comparable among *P. nigrum*, *P. trineuron*, and *P. walkeri* (24.2–27.5%), but substantially higher in *P. zeylanicum* (81.6%). Accordingly, *P. zeylanicum* exhibited a markedly lower proportion of single-copy BUSCOs (16.9%) compared with the other three species (69.1–74.3%).

The proportion of repetitive DNA ranged from 34.62% in *P. zeylanicum* to 47.92% in *P. nigrum*, with intermediate values in *P. trineuron* (41.35%) and *P. walkeri* (41.08%). Notably, despite having the largest genome assembly, *P. zeylanicum* exhibited the lowest relative repetitive DNA content. Annotations obtained from BRAKER3 identified 39,341, 39,012, and 31,995 protein-coding genes (after keeping only longest isozyme) in *P. nigrum*, *P. trineuron*, and *P. walkeri*, respectively, whereas 65,870 protein-coding genes were predicted in *P. zeylanicum*.

Intraspecific synteny analyses in *P. nigrum* identified eleven homologous chromosome pairs. The remaining four chromosomes exhibited a more complex syntenic pattern, with both chromosomes 1 and 23 sharing syntenic blocks with chromosomes 2 and 14. Detailed results of the pairwise synteny analyses are provided below.

|  | **Hu et al. (2019)** | **Our assembly** |
| --- | --- | --- |
| Genome size | 761 Mb | 829 Mb |
| Total no. of contigs | 1300 | 346 |
| Total no. of scaffolds | 45 | 260 |
| Chromosome-level pseudomolecules | 26 | 26 |
| Unplaced scaffolds | 19 | 234 |
| Contig N50 (Mb) | 1 | 10 |
| Scaffold N50 (Mb) | 29 | 26 |
| BUSCO complete (%) | 98.1 | 98.5 |
| Single-copy BUSCOs (%) | 61.5 | 74.1 |
| Duplicated BUSCOs (%) | 36.7 | 24.3 |
| Fragmented BUSCOs (%) | 0.2 | 0.2 |
| Missing BUSCOs (%) | 1.6 | 1.4 |
| Assembly gaps (%) | 0.591 | 0.001 |
| BUSCO genes with internal stop codons (%) | 35.2 | 38.3 |

**Supplementary table S1.** Assembly statistics of our newly generated assembly of *P. nigrum* and the Hu et al. 2019.

|  | **Hu et al. (2019)** | **Our annotation** |
| --- | --- | --- |
| Predicted proteins | 63,466 | 39,341 |
| Complete BUSCOs (%) | 82.3 | 96.8 |
| Single-copy BUSCOs (%) | 58.2 | 79.1 |
| Duplicated BUSCOs (%) | 24.1 | 17.7 |
| Fragmented BUSCOs (%) | 6.9 | 0.6 |
| No. of fragmented BUSCOs | 111 | 10 |
| Missing BUSCOs (%) | 10.8 | 2.5 |
| No. of missing BUSCO genes | 174 | 41 |

**Supplementary table S2.** BUSCO analyses in protein mode of our newly generated assembly of *P. nigrum* and the Hu et al. 2019.

|  | ***P. nigrum*** | ***P. trineuron*** | ***P. walkeri*** | ***P. zeylanicum*** |
| --- | --- | --- | --- | --- |
| PacBio HiFi data generated | 141.3 Gb | 95.8 Gb | 104.6 Gb | 182.49 Gb |
| Mean HiFi read length | 18.6 kb | 17.8 kb | 19.5 kb | 9,619.3 kb |
| Genome assembly size | 828.7 Mb | 810.3 Mb | 634.9 Mb | 1317.5 Mb |
| Scaffolds | 260 | – | – | – |
| Contigs | 346 | 473 | 147 | 2,499 |
| Contig N50 | 26 Mb | 4 Mb | 21 Mb | 6 Mb |
| L50 | 12 | 53 | 11 | 62 |
| L90 | 28 | 194 | 26 | 320 |
| Repetitive DNA (%) | 47.92 | 41.35 | 41.08 | 34.62 |
| Complete BUSCOs (%) | 98.5 | 96.6 | 98.5 | 98.5 |
| Single-copy BUSCOs (%) | 74.1 | 69.1 | 74.3 | 16.9 |
| Duplicated BUSCOs (%) | 24.3 | 27.5 | 24.2 | 81.6 |
| Fragmented BUSCOs (%) | 0.2 | 0.6 | 0.3 | 0.2 |
| Missing BUSCOs (%) | 1.4 | 2.8 | 1.2 | 1.3 |
| Predicted protein-coding genes | 39,341 | 39,012 | 31,995 | 65,870 |

**Supplementary table S3.** Assembly statistics of our newly generated assembly of *P. nigrum* and the draft genomes of three Sri Lankan endemics.

| **Species** | **Assembly** | **Assembly size (Mb)** | **Unsupported *k*-mers** | **QV** | **Estimated consensus accuracy (%)** |
| --- | --- | --- | --- | --- | --- |
| *P. nigrum* | Primary assembly | 828.70 | 6,094 | 66.2 | 99.999976 |
|  | Haplotype 1 | 921.50 | 57,197 | 57.0 | 99.999800 |
|  | Haplotype 2 | 817.50 | 12,406 | 63.1 | 99.999951 |
| *P. trineuron* | Primary assembly | 1,192.56 | 108,923 | 55.3 | 99.999705 |
|  | Haplotype 1 | 1,068.69 | 157,437 | 53.2 | 99.999521 |
|  | Haplotype 2 | 820.78 | 16,180 | 62.0 | 99.999937 |
| *P. walkeri* | Primary assembly | 634.87 | 2,939 | 68.3 | 99.999985 |
|  | Haplotype 1 | 684.25 | 39,898 | 57.3 | 99.999814 |
|  | Haplotype 2 | 612.85 | 5,915 | 65.1 | 99.999969 |
| *P. zeylanicum* | Primary assembly | 2,153.49 | 384,081 | 52.4 | 99.999425 |
|  | Haplotype 1 | 2,048.58 | 360,689 | 52.5 | 99.999438 |
|  | Haplotype 2 | 1,317.46 | 43,312 | 59.7 | 99.999893 |

**Supplementary table S4.** Summary of assembly consensus accuracy and completeness obtained from Merqury analyses.

**Comparison with the previous *P. nigrum* reference genome**

Our comparative analysis of our *P. nigrum* genome assembly with the previously published reference genome by Hu et al. (2019) showed that both assemblies achieve high levels of overall completeness (98.5% vs. 98.1%) with similarly low proportions of missing and fragmented genes in the genome mode of BUSCO. The markedly higher proportion of duplicated BUSCOs in the Hu et al. assembly suggests the presence of uncollapsed haplotypes or redundancy, a common issue in assemblies generated from earlier long-read technologies (Wenger et al. 2019). In contrast, the reduced duplication rate in our assembly supports a more accurate haploid representation of the genome. The observed difference in total genome size (829 Mbp vs. 761 Mb) further supports the notion that the new assembly captures genomic regions that were previously collapsed or unresolved. The larger genome size of our assembly is also more consistent with independent genome size estimates (Metschina et al. 2026), suggesting more complete reconstruction. Importantly, this increase in size is not accompanied by elevated duplication rates, but is indicative of higher sequence recovery rather than redundancy.

The most pronounced distinction between the assemblies emerges at the level of gene annotation. The protein set derived from our assembly shows a substantial improvement in BUSCO completeness (96.8.0% vs. 82.3%), accompanied by a strong reduction in fragmented and missing genes. The larger number of predicted proteins in the Hu et al. reference (63.466) likely reflects redundant gene models, potentially arising from duplications or annotation artifacts such as multiple isozyme predictions. In contrast, the recently published high-quality reference genome of *Piper sarmentosum* reported 39.154 protein-coding genes (Luo et al. 2026), a number consistent with the 39.341 genes predicted in our assembly. The higher proportion of single-copy BUSCOs and reduced duplication rate in our assembly indicate a less redundant and more biologically realistic gene set and provides additional support for the accuracy and completeness of our gene annotation.

In summary, these results demonstrate that although both genome assemblies provide a largely complete representation of the *P. nigrum* genome, our assembly offers clear advantages in contiguity, reduced redundancy, and annotation quality. Nevertheless, it should be noted that the Hi-C data used for scaffolding were derived from a different specimen of *P. nigrum*, which introduces the possibility of structural discrepancies. Therefore, we propose our assembly of *P. nigrum* as an alternative to the reference genome.

| **Parameter** | **Test 1** | **Test 2** | **Test 3** |
| --- | --- | --- | --- |
| Foreground branch | PnBAHD26 (Chr12) | PnBAHD26 (Chr12/20) | PnBAHD70 (Chr9) |
| lnL alternative | −2859.009167 | −2859.009146 | −2859.009104 |
| lnL null | −2859.009230 | −2859.009130 | −2859.009104 |
| LRT (2ΔlnL) | 0.000126 | 0 | 0 |
| Raw *P*-value | 0.99104 | 1.000 | 1.000 |
| BH-adjusted *P*-value | 1.000 | 1.000 | 1.000 |
| BEB-supported sites | None | None | None |
| Significant positive selection | No | No | No |

**Supplementary table S5.** Results of CODEML branch-site tests for episodic positive selection on three branches exhibiting elevated dN/dS (ω) within the piperine synthase gene family. For each foreground branch, the alternative branch-site model A was compared with the corresponding null model (ω₂ = 1) using a likelihood-ratio test (2ΔlnL). P-values were adjusted for multiple testing using the Benjamini–Hochberg method. Individual codon sites potentially subject to positive selection were assessed using the Bayes empirical Bayes (BEB) approach.

Visualization of homeologous genomic regions and associated gene anchors. Homeologous loci visualized in JBrowse2 through synteny analysis. Homologous gene anchors connecting collinear chromosome segments are highlighted with red ribbons.

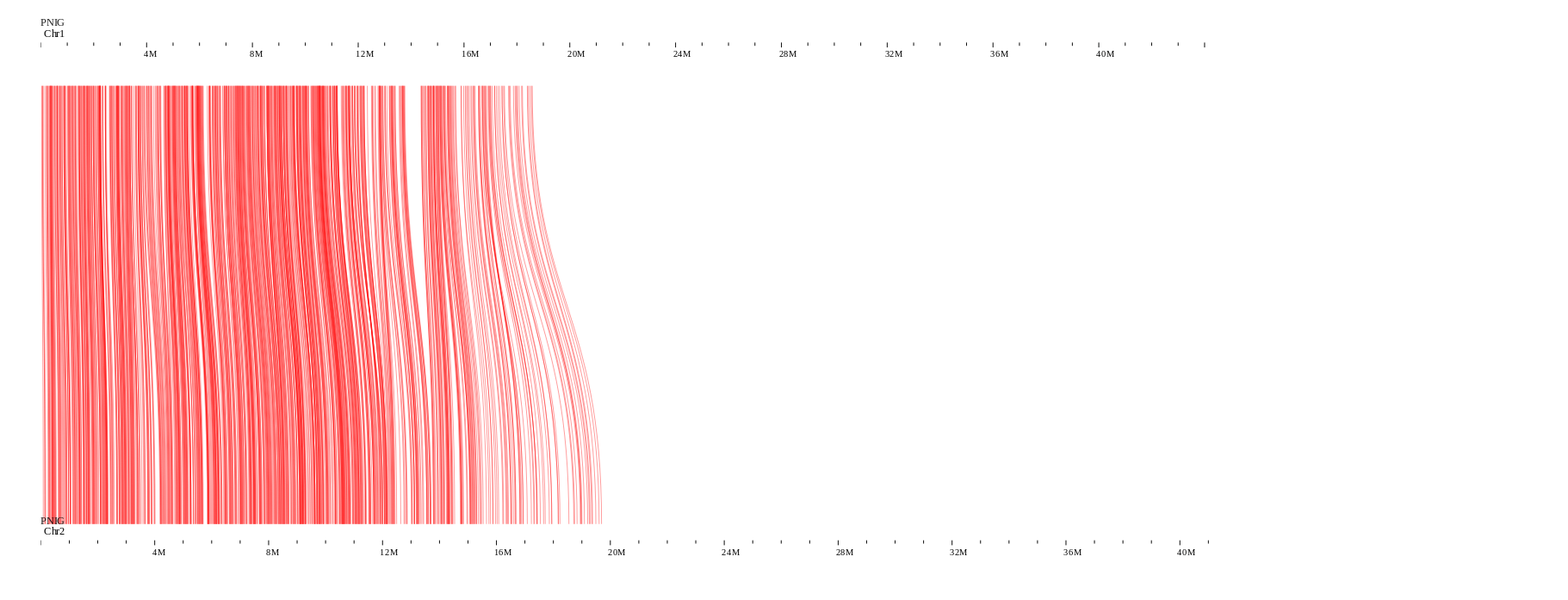
Chr 1 vs. Chr2

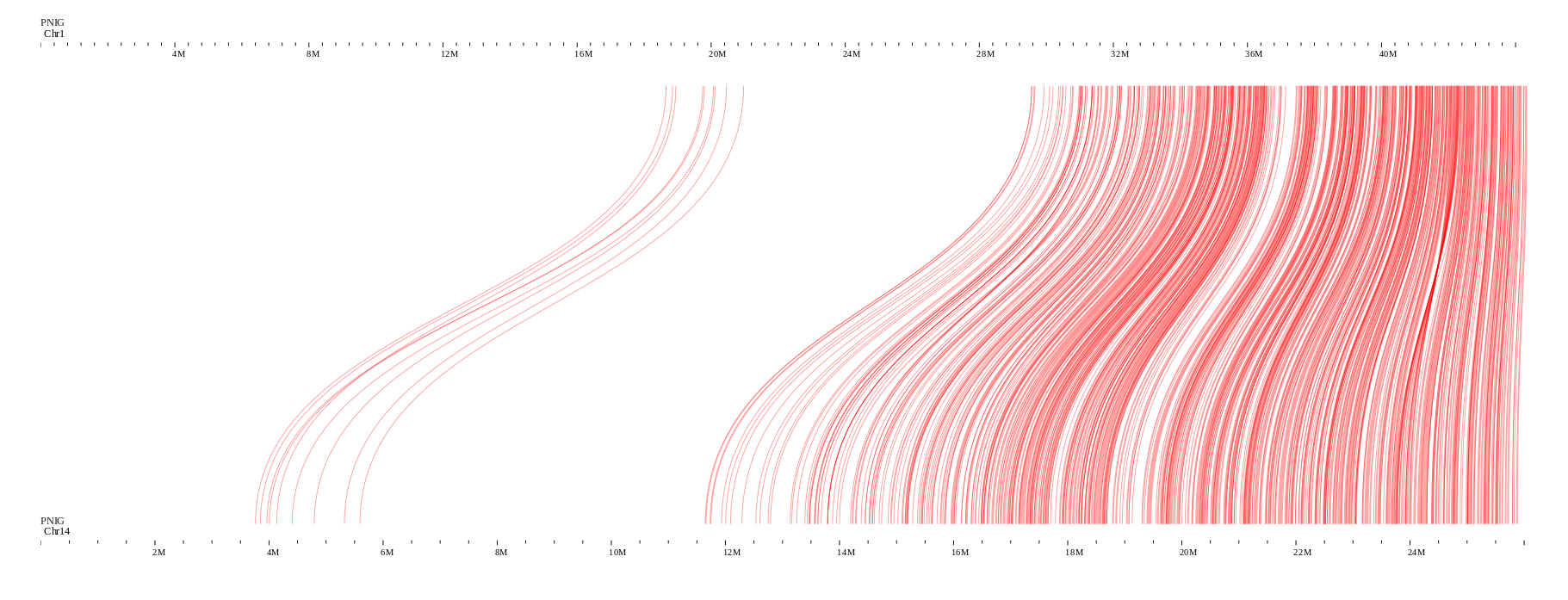
Chr1 vs. Chr14

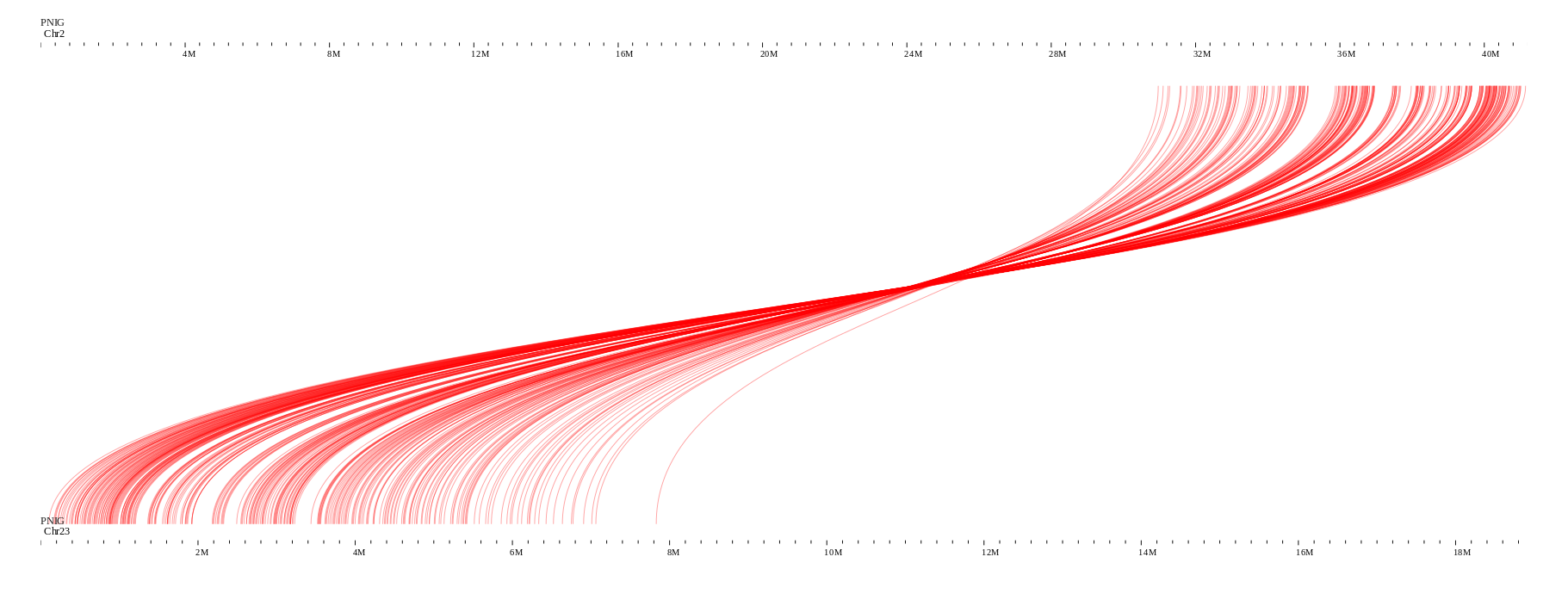
Chr2 vs. Chr23

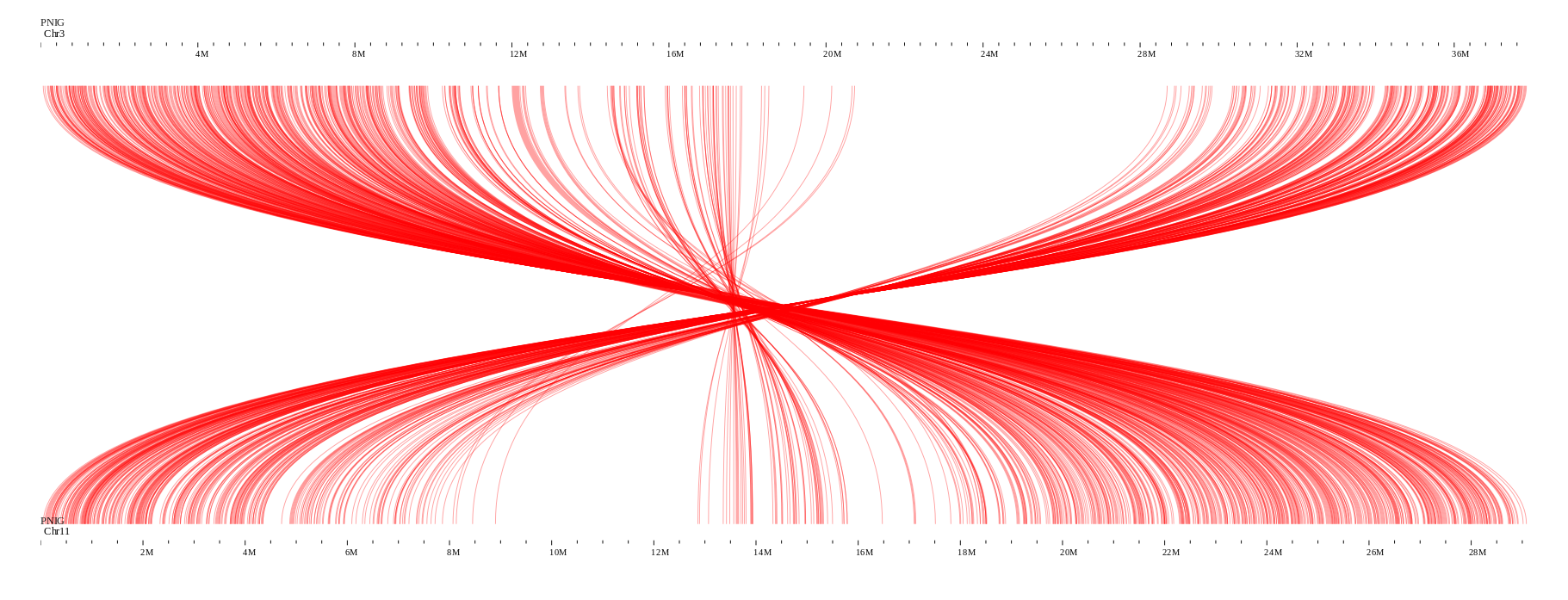
Chr3 vs. Chr11

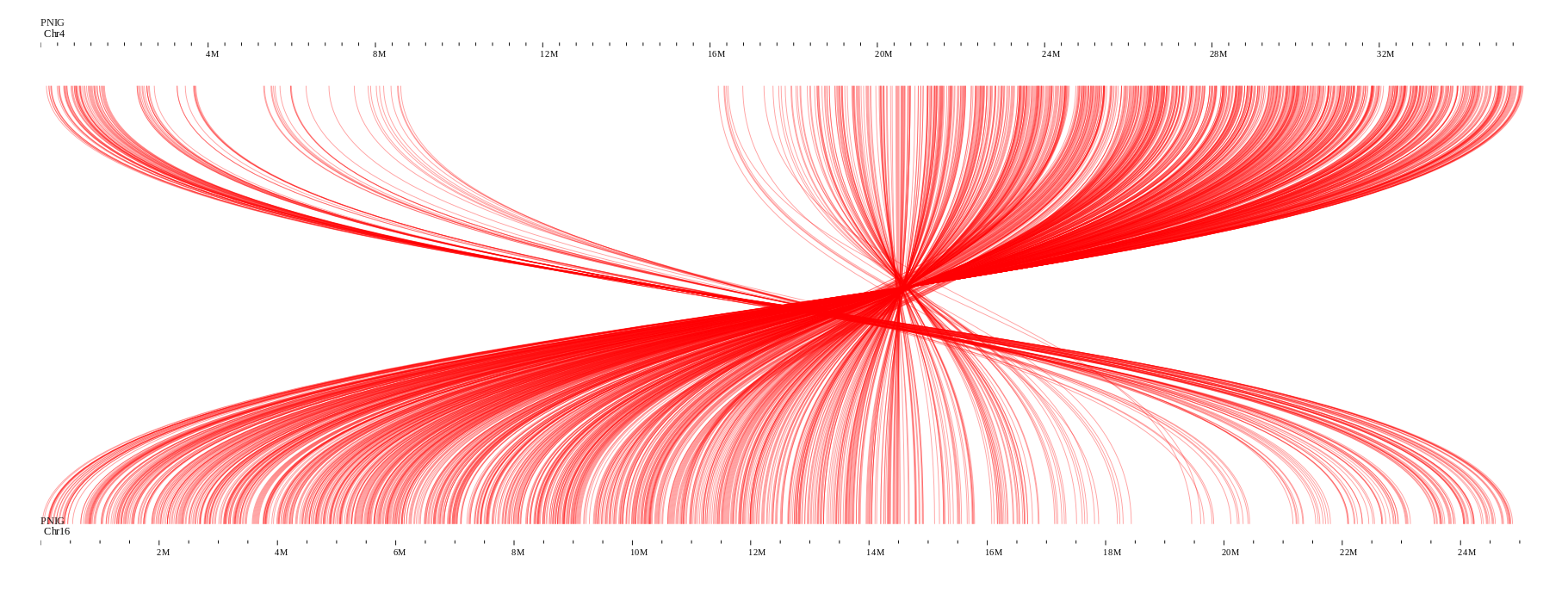
Chr4 vs. Chr16

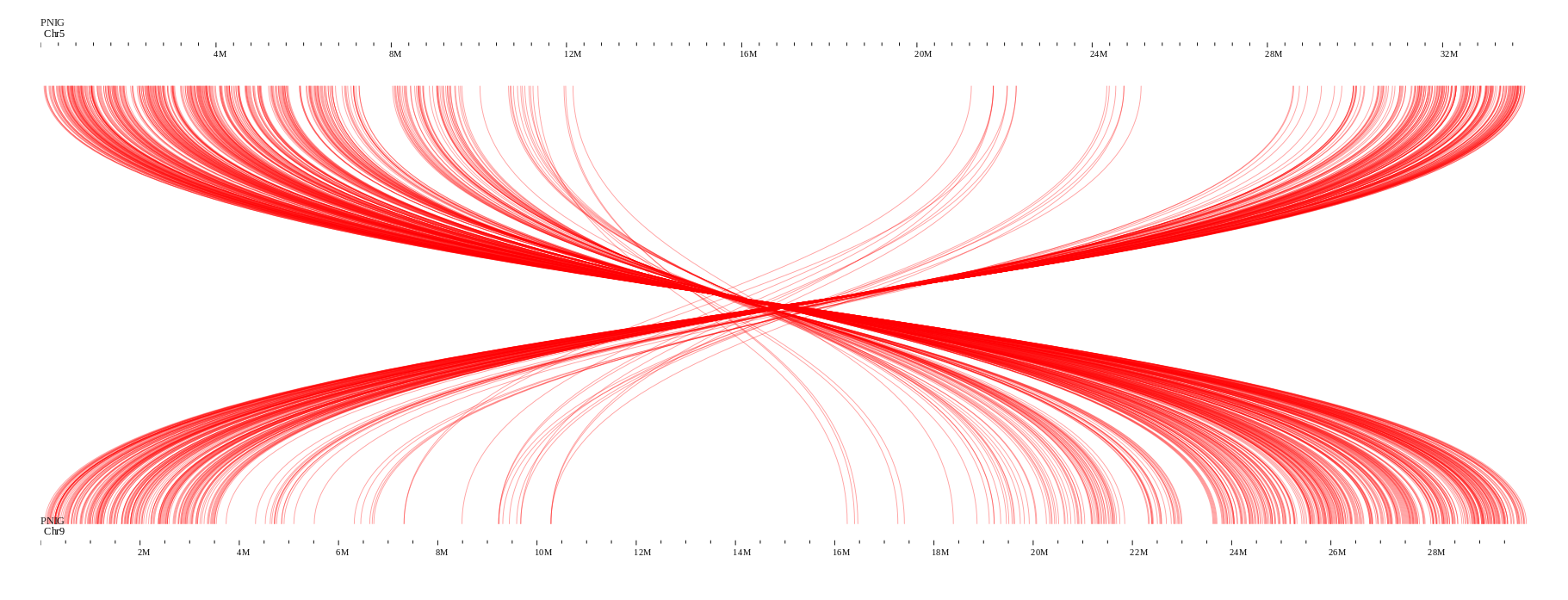
Chr5 vs. Chr9

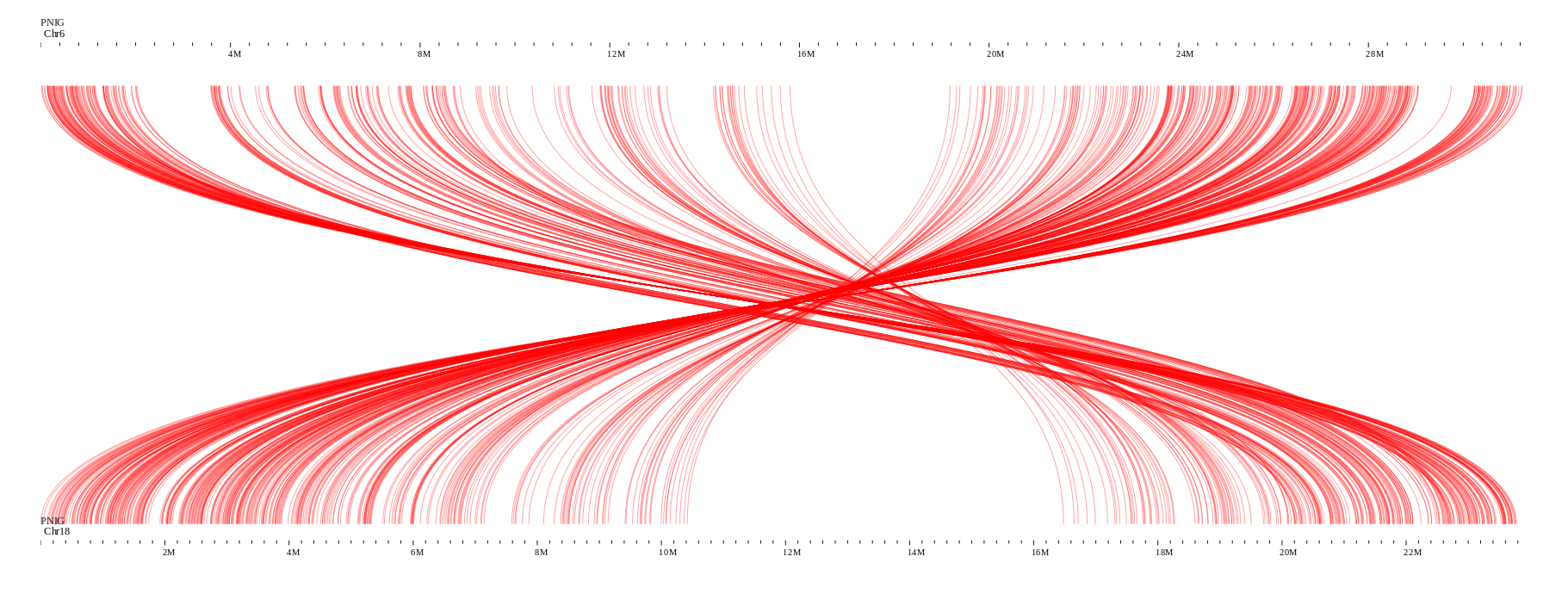
Chr6 vs. Chr18

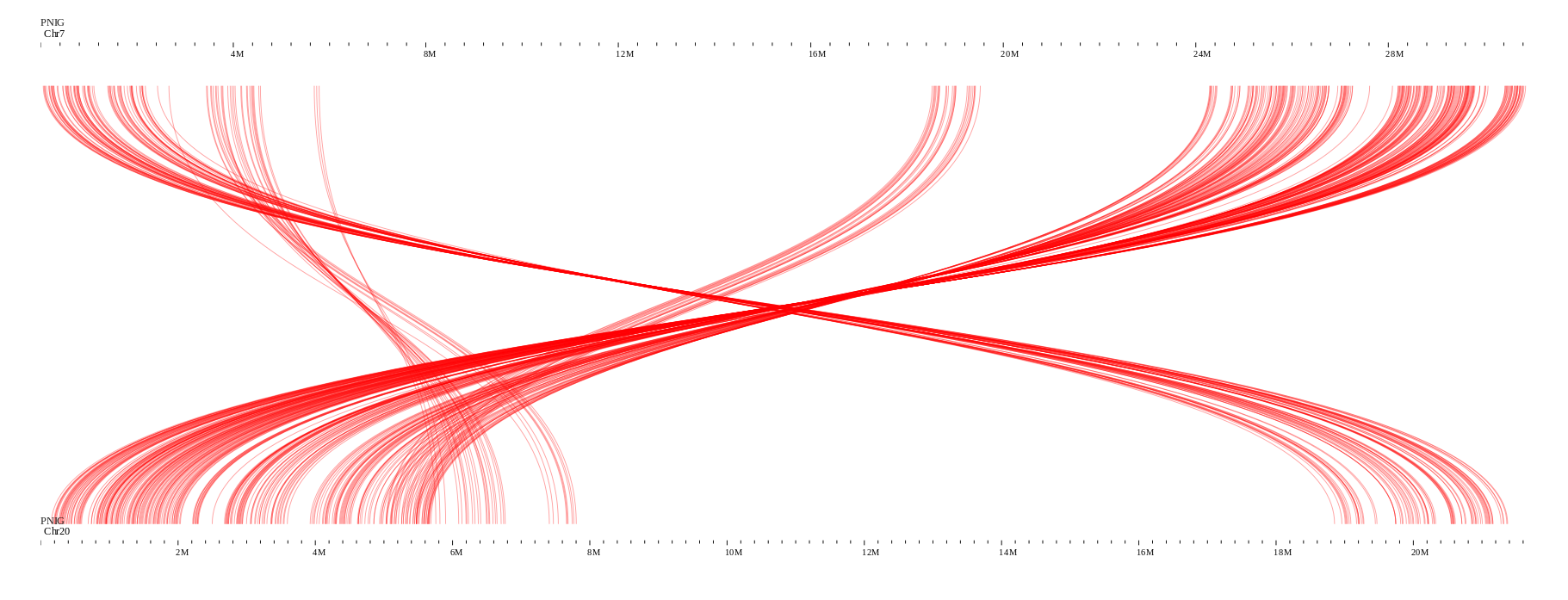
Chr7 vs. Chr20

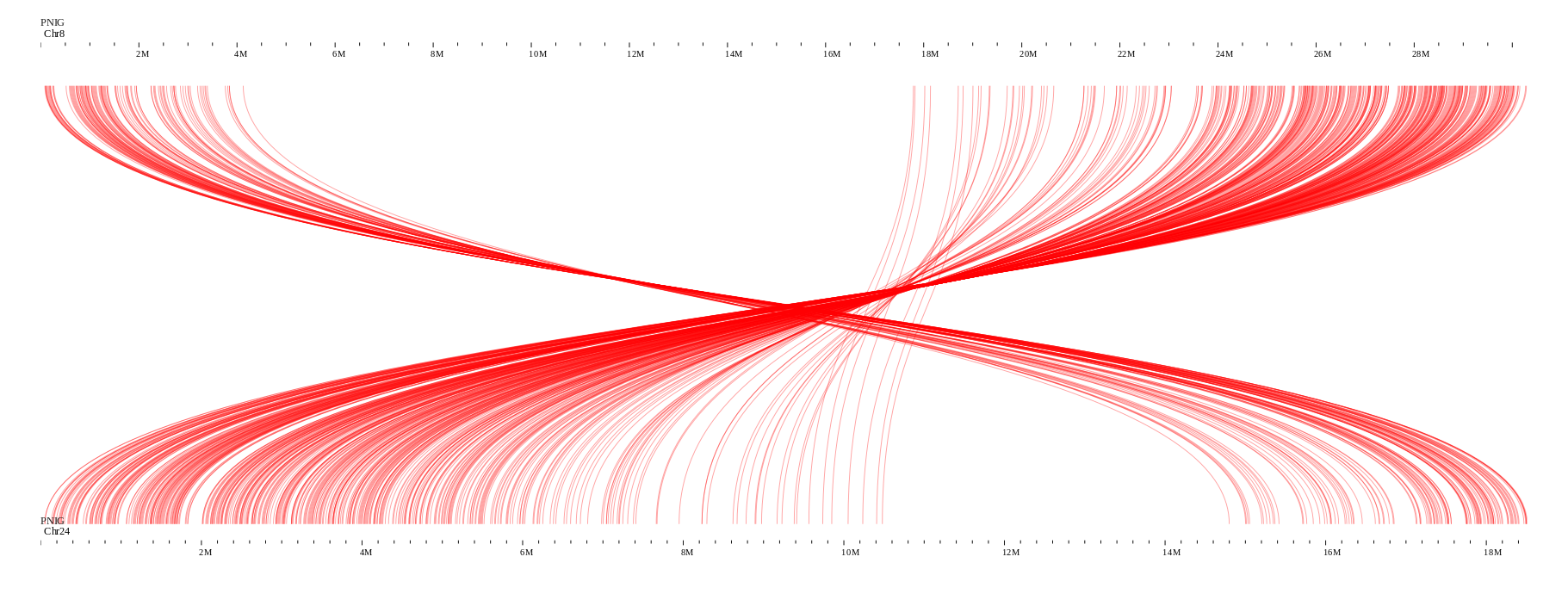
Chr8 vs. Chr24

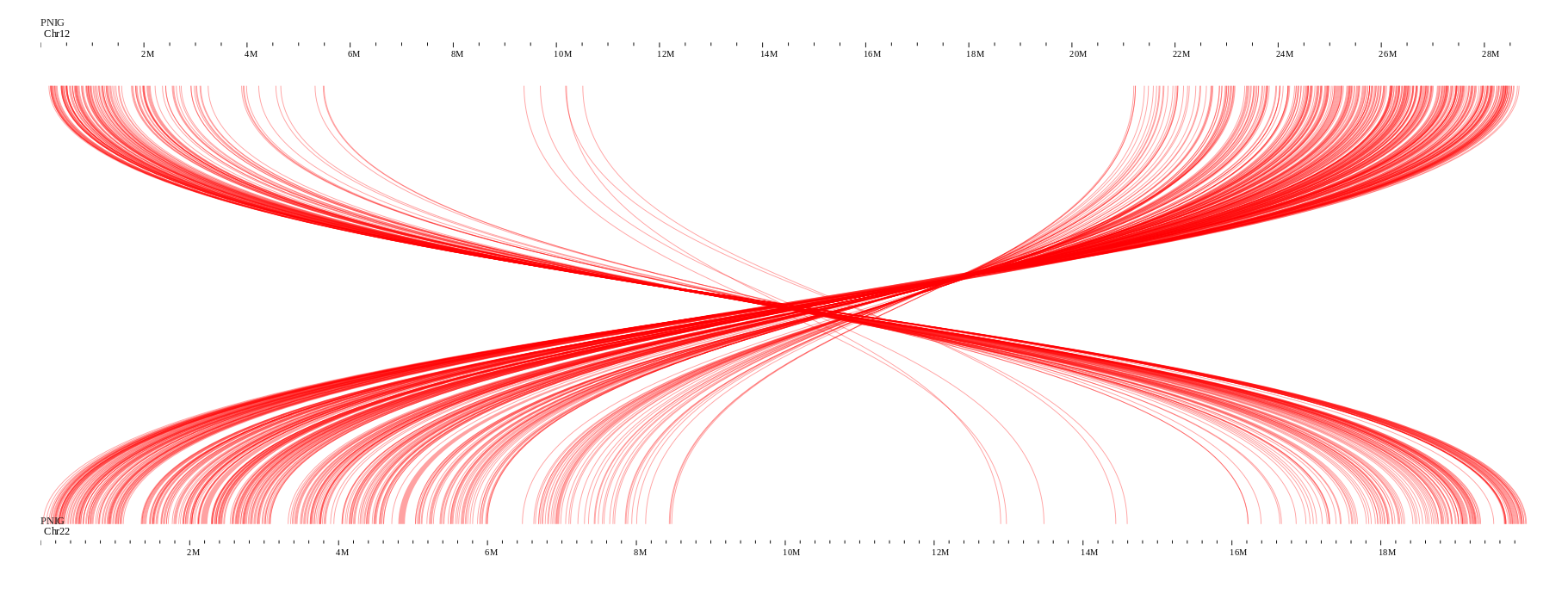
Chr12 vs. Chr22

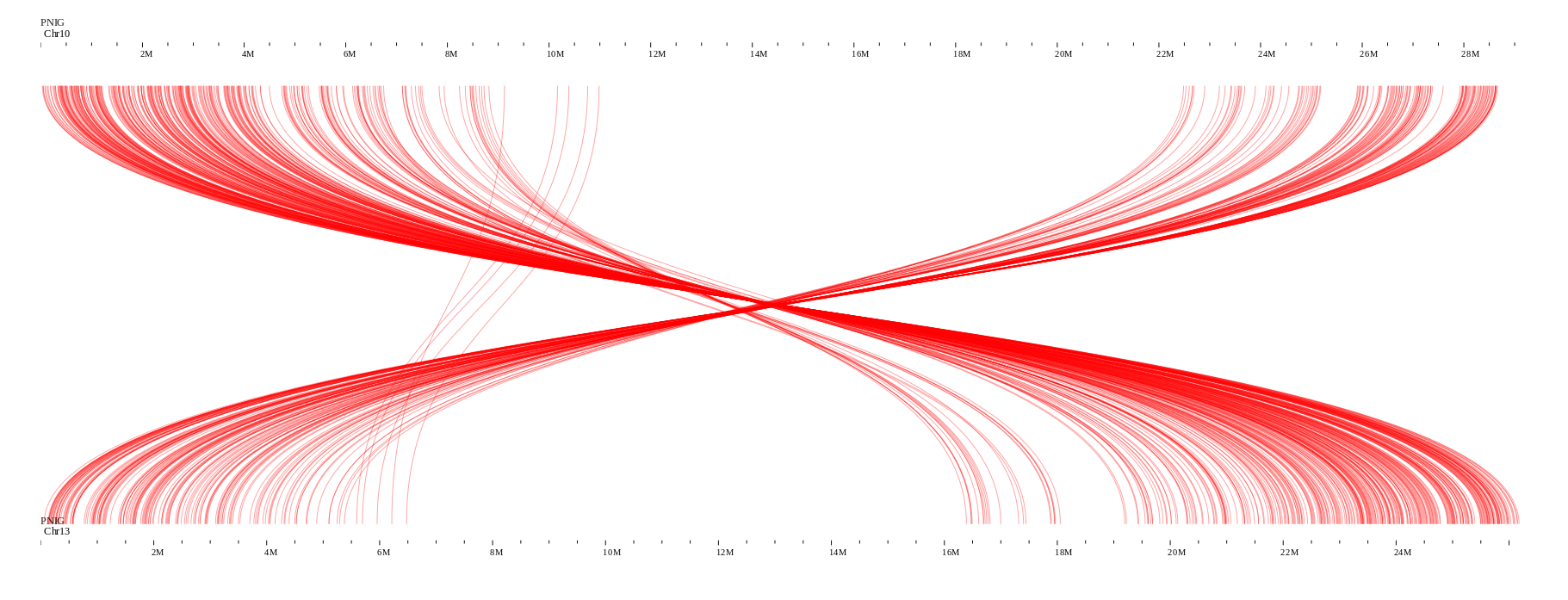
Chr10 vs. Chr13

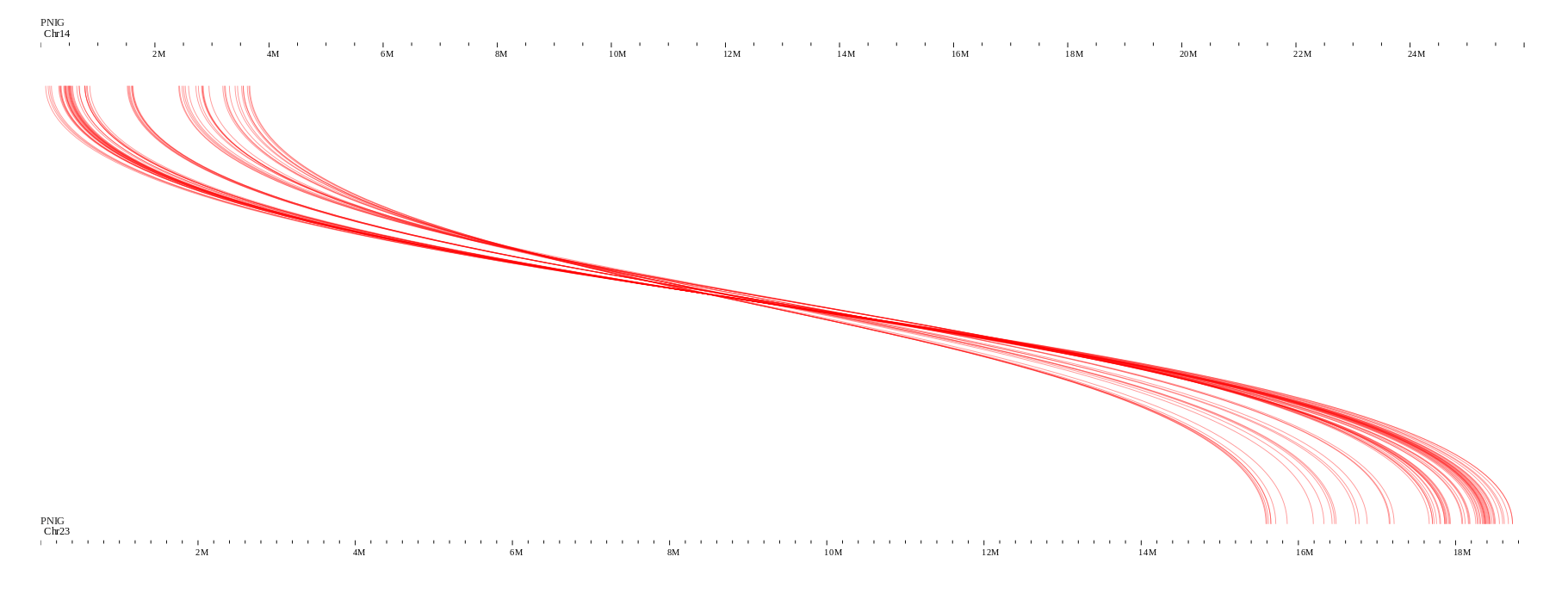
Chr14 vs. Chr23

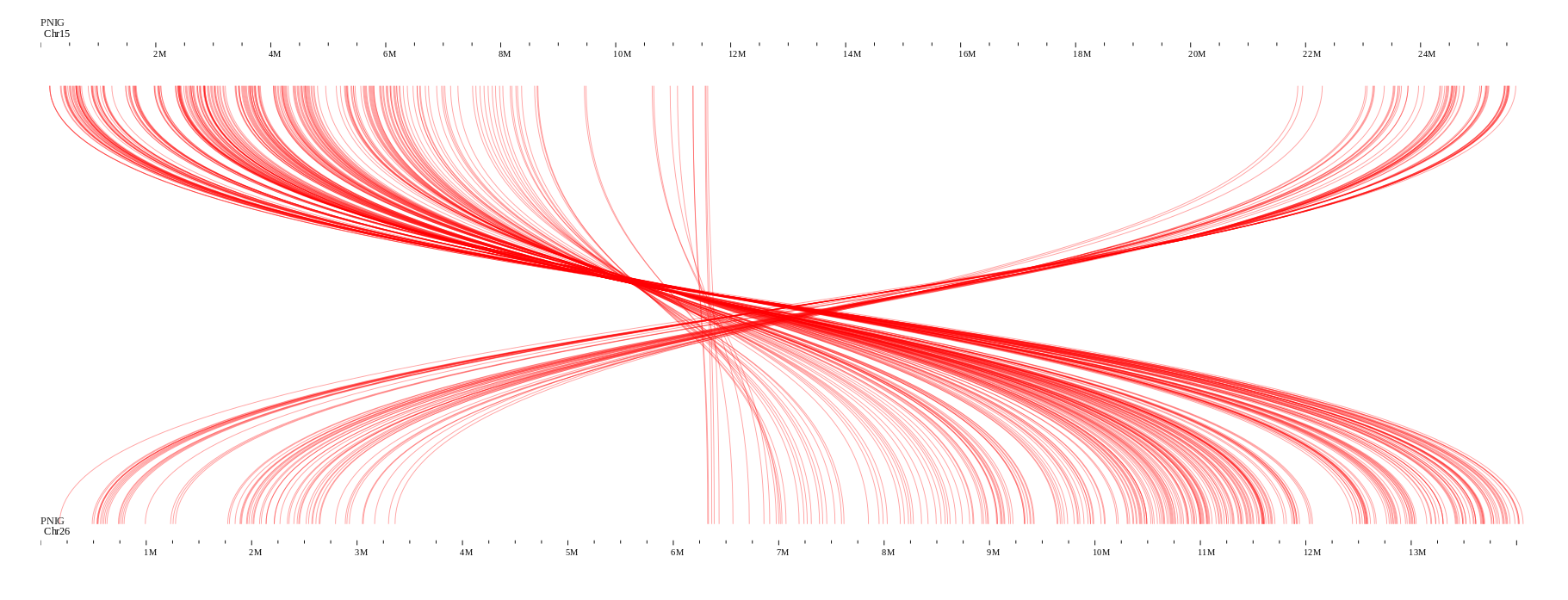
Chr15 vs. Chr26

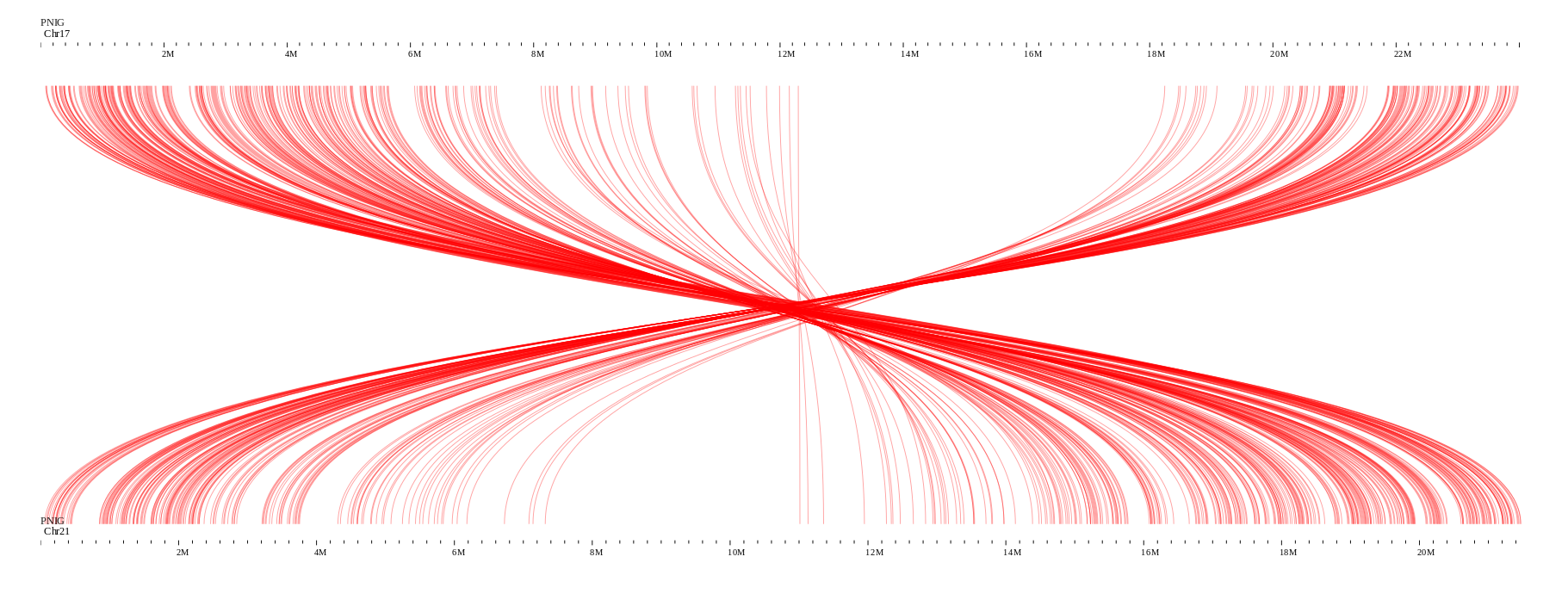
Chr17 vs. Chr21

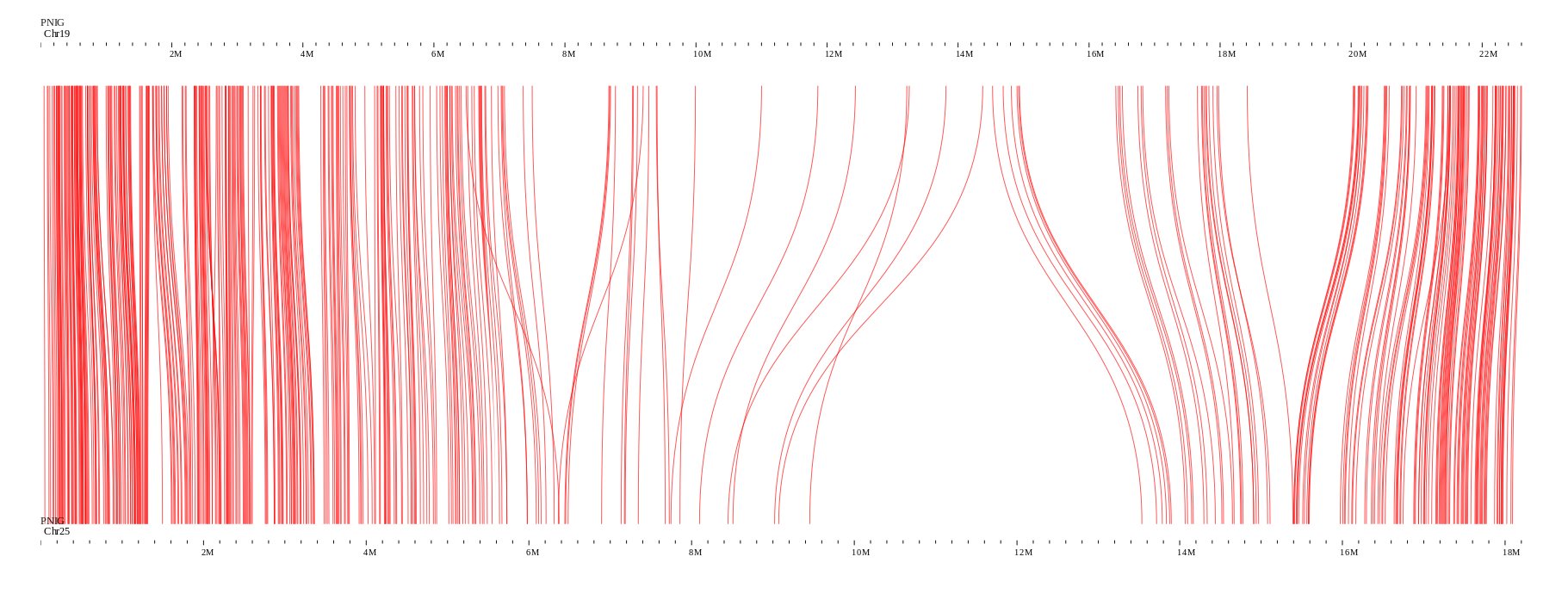
Chr19 vs. Chr25
