## Supplementary Data S4 for "Genomic insights into the evolution of gene families involved in piperine biosynthesis in *Piper nigrum* and three Sri Lankan endemic *Piper* species"

**Supplementary Data S1** - Methods used for identification of major compounds in *P. walkeri* and *P. trineuron*.

### Methods:

Analytical HPLC-UV-DAD measurements were conducted on Agilent 1100 series coupled with UV-diode array detection at 230 and 400 nm, and a Hypersil BDS column (100 × 4 mm, 3 μm particle size). An aq. buffer containing 15 mM H3PO4 and 1.5 mM tetrabutylammonium hydroxide (A) and MeOH (B) were used as eluents. The following elution system was applied: From 55–95% B within 8 min, and 95% B was kept for 5.0 min, with a flow rate of 0.5 mL/min. The injection volume was 5.0 μL. The conc. of the crude methanolic extracts for comparative HPLC measurements were set at 4 mg/mL; commercially available piperine (Sigma-Aldrich) was used as standard. Analytical thin-layer chromatography (TLC) was performed on aluminum plates precoated with silica gel 60 F254 (thickness 0.2 mm) plates (Merck). Preparative TLC was accomplished on glass plates precoated with silica gel 60 F254 (thickness 0.25 mm) plates (Merck). UV-light at 254 and 366 nm as well as the anisaldehyde-sulfuric acid reagent was used for the detection of compounds on the plates.

### Extraction and isolation (*Piper trineuron*)

Freeze-dried and subsequently over silica gel stored immature fruits (9.3 g) were ground and repeatedly extracted under sonication with petrolether yielding 0.43 g highly lipophilic extract. The remaining plant material was further extracted with methanol using sonication. The filtered extracts were pooled and the solvent evaporated using a rotary evaporator. Comparative HPLC analyses revealed similar chromatograms of both extracts obtained. Due to the less complexity and the presence of the major compounds was the petrolether phase selected for further preparative separation. The pooled petrolether phases were evaporated, adsorbed on 2 g silica gel 60 (0.2–0.5 mm grain size), applied to the chromatography column, and further chromatographed over silica gel 60 (15 g silica gel, 40–63 µm grain size; column number K01) in a step-wise gradient with mixtures consisting of petrolether and ethyl acetate in ratios 97.5:2.5, 95:5, 90:10, 80:20, 70:30, 60:40, 0:100 (50 mL each) in 10% steps. This step yielded in total 33 fractions in size between 5 and 30 mL. Fraction K01-22 (46 mg), containing impure compound (**3**), was purified by size-exclusion chromatography over Sephadex LH20® eluted with pure acetone. This step afforded 8.6 mg of compound (**3**). The pooled fractions K01-29–31 (7.3 mg), containing impure compound (**2**), was also purified like compound (**3**). This afforded 2.2 mg of compound (**2**). Fraction K01-24, contained impure (**1**), was purified by repeated preparative TLC eluted with petrolether/ethyl acetate mixtures in the ratios 90:10, 80:20, 70:30 and 60:40. This afforded 3.0 mg of compound (**1**).

### Extraction and isolation (*Piper walkeri*)

Ground fruits (5.1 g) were defatted with petrolether (0.2 g extract) and subsequently repeated extracted with methanol using sonication. This afforded 0.3 g crude methanolic extract after evaporation of the solvent. The crude methanolic extract was suspended in deion. water and extracted three times with petrolether containing 3% ethyl acetate to remove most of the chlorophylls present. The remaining aqueous phase was subsequently extracted another three times with chloroform pretreated with aluminiumoxide to remove traces of HCl. The pooled chloroform phases were evaporated (29.5 mg) and subjected to size-exclusion chromatography over Sephadex LH20® eluted with pure methanol. In total 46 fractions á 5 mL were collected. This step gave 2.5 mg of compound (**4**) (benzoic acid) and 1.4 mg of compound (**5**).

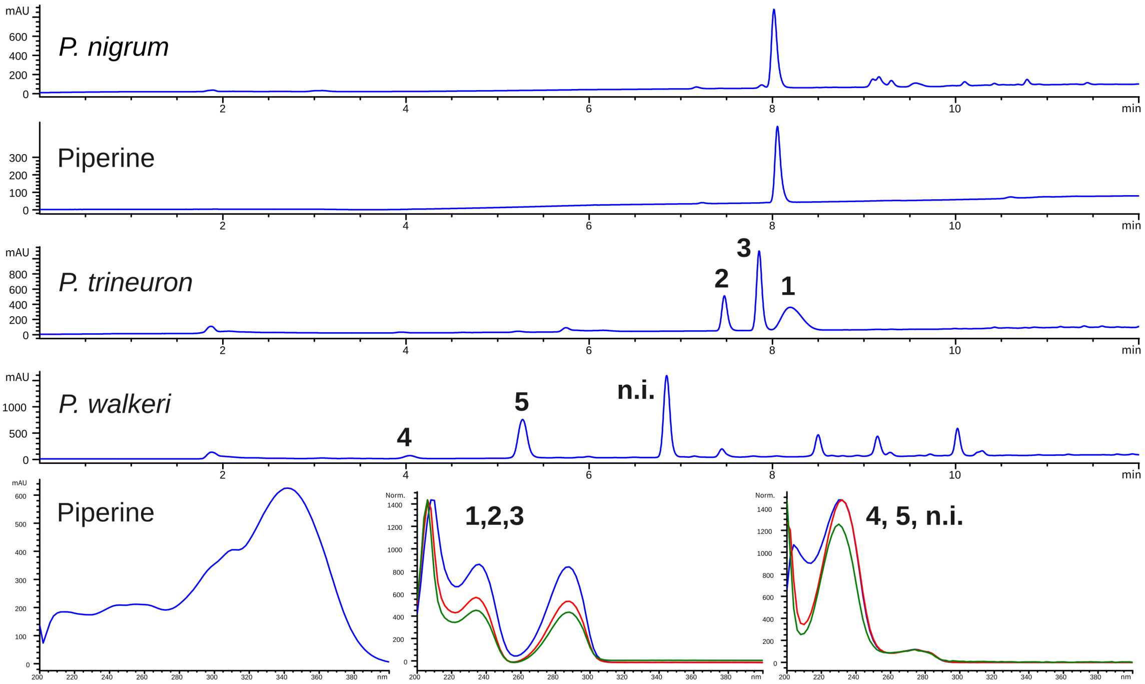


Fig. S1. HPLC-UV-PDA chromatograms of crude methanolic extracts from fruits of the investigated *Piper* species and piperine. The UV spectra of the identified cubebin derivatives (**1–3**) and the compounds identified from *P. walkeri* (**4** and **5**). n.i.= not identified.

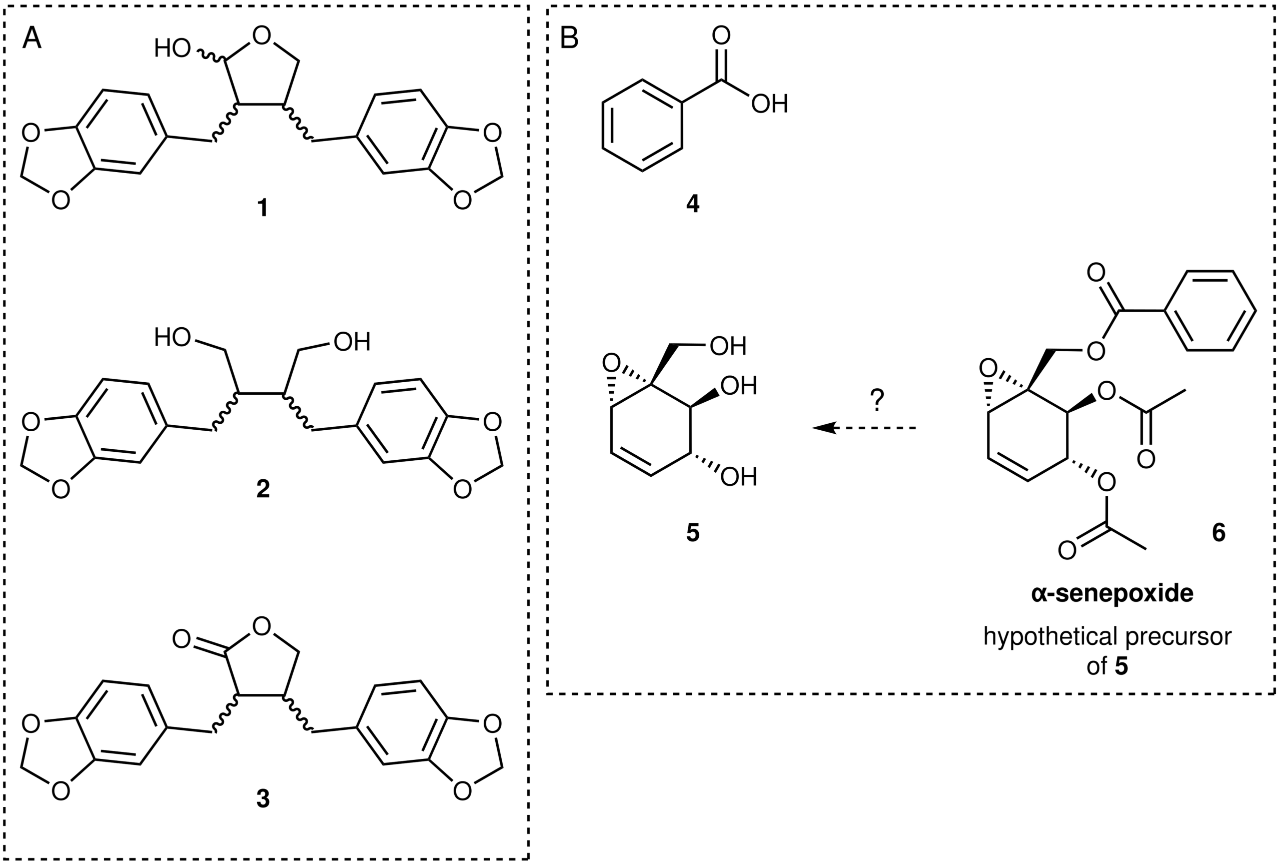


Fig. S2. Isolated compounds from fruits of *P. trineuron* (A) and *P. walkeri* (B). Stereochemistry in cubebin derivatives is not indicated.

Experimental (NMR):

All NMR spectra were recorded on a Bruker Avance Neo 400 (resonance frequencies 400.19 MHz for $^{1}H$ and 100.63 MHz for $^{13}C$) equipped with a 5 mm $N_2$-cooled cryo probe head (Prodigy) with z–gradients with standard Bruker pulse programmes. The samples were dissolved either in 0.6 mL of $CDCl_3$ (99.8 % D) or $CD_3OD$ (99.8 % D). Chemical shifts are given in ppm, referenced to residual solvent signals ($CDCl_3$: $\delta_H$ 7.26 ppm, $\delta_C$ 77.0 ppm, $CD_3OD$: $\delta_H$ 3.31 ppm, $\delta_C$ 49.0 ppm). $^{1}H$ NMR data were collected with 32k complex data points and apodized with a Gaussian window function (lb = −0.3 Hz and gb = 0.3 Hz) prior to Fourier transformation. $^{13}C$ spectrum with WALTZ16 $^{1}H$ decoupling was acquired using 64k data points. Signal-to-noise enhancement was achieved by multiplication of the FID with an exponential window function (lb = 1Hz). All two-dimensional experiments were performed with 1k × 256 data points, while the number of transients and the sweep widths were optimized individually. HSQC experiment was acquired using adiabatic pulse for inversion of $^{13}C$ and GARP-sequence for broadband $^{13}C$-decoupling, optimized for $^{1}J_{(CH)}$ = 145 Hz. The long-range C,H coupling constant was set to 8 Hz in the HMBC spectra.

*Cubebin, [3,4-bis(1,3-benzodioxol-5-ylmethyl)tetrahydro-2-furanol]*, (**1**):

$^{1}H$ NMR, $CDCl_3$ δ [ppm]: 6.50 – 6.75 (*m*, 6H, H-2, H-5, H-6), 5.90-5.95 (*m*, 4H, 2x $O\text{-}CH_2\text{-}O$), 5.22 (*br.s*, 1H, H-9), 4.10 (*dd*, *J* = 8.2 + 8.0 Hz, H-9a), 4.01 (*dd*, *J* = 8.5 + 7.1 Hz, H-9a), 3.79 (*dd*, *J* = 8.5 + 7.7 Hz, H-9b), 3.58 (*dd*, *J* = 8.4 + 7.4 Hz, H-9b), 2.75 (*m*, H-7a, H-7’a), 2.65 (*m*, H-7’a), 2.60 (*m*, H-7a, H-7b, H-7’b), 2.44 (*m*, H-7b, H-7’b, H-8), 2.15 (*m*, H-8, H-8’), 2.01 (*m*, H-8’).

$^{13}C$ NMR, $CDCl_3$ δ [ppm]: 147.70 (C-3, C-3’), 147.64 (C-3, C-3’), 147.56 (C-3, C-3’), 147.54 (C-3, C-3’), 145.95 (C-4, C-4’), 145.92 (C-4, C-4’), 145.78 (C-4, C-4’), 145.74 (C-4, C-4’), 134.48 (C-1’), 134.12 (C-1, C-1’), 133.86 (C-1), 133.29 (C-1, C-1’), 121.73 (C-6), 121.60 (C-6), 121.42 (C-6’), 121.37 (C-6’), 109.31 (C-2, C-2’), 109.16 (C-2, C-2’), 108.93 (C-2, C-2’), 108.90 (C-2, C-2’), 108.21 (C-5, C-5’), 108.16 (C-5, C-5’), 108.09 (C-5, C-5’), 108.08 (C-5, C-5’), 103.38 (C-9’), 100.86 ($O\text{-}CH_2\text{-}O$), 100.85 ($O\text{-}CH_2\text{-}O$), 100.81 ($O\text{-}CH_2\text{-}O$), 100.78 ($O\text{-}CH_2\text{-}O$), 98.86 (C-9’), 72.66 (C-9), 72.27 (C-9), 53.13 (C-8’), 52.08 (C-8’), 45.89 (C-8), 42.87 (C-8), 39.23 (C-7), 38.91 (C-7), 38.44 (C-7’), 33.63 (C-7’).

*Dihydrocubebin, [2,3-bis(1,3-benzodioxol-5-ylmethyl)-1,4-butanediol]*, (**2**):

$^{1}H$ NMR, $CDCl_3$ δ [ppm]: 6.72 (*d*, 1H, *J* = 7.8 Hz, H-5), 6.64 (*d*, 1H, *J* = 1.6 Hz, H-2), 6.61 (*dd*, 1H, *J* = 7.8 + 1.6 Hz, H-6), 5.93 (*s*, 2H, $O\text{-}CH_2\text{-}O$), 3.80 (*dd*, 1H, *J* = 11.4 + 2.0 Hz, H-9a), 3.52 (*dd*, 1H, *J* = 11.4 + 4.6 Hz, H-9b), 2.76 (*dd*, 1H, *J* = 13.8 + 8.7 Hz, H-7a), 2.62 (*dd*, 1H, *J* = 13.8 + 5.9 Hz, H-7b), 1.84 (*m*, 1H, H-8).

$^{13}C$ NMR, $CDCl_3$ δ [ppm]: 147.6 (C-3), 145.8 (C-4), 134.3 (C-1), 121.8 (C-6), 109.3 (C-2), 108.1 (C-5), 100.8 ($O\text{-}CH_2\text{-}O$), 60.5 (C-9), 44.3 (C-8), 35.9 (C-7).

*Hinokinin, [3,4-bis(1,3-benzodioxol-5-ylmethyl)dihydro-2(3*H*)-furanone]*, (**3**)*:*

$^{1}H$ NMR, $CDCl_3$ δ [ppm]: 6.73 (*d*, 1H, *J* = 7.9 Hz, H-5’), 6.70 (*d*, 1H, *J* = 8.3 Hz, H-5), 6.63 (*d*, 1H, *J* = 1.8 Hz, H-2’), 6.60 (*dd*, 1H, *J* = 7.9 + 1.8 Hz, H-6’), 6.46 (*m*, 2H, H-2, H-6), 5.92-5.95 (*m*, 4H, 2x $O\text{-}CH_2\text{-}O$), 4.13 (*dd*, 1H, *J* = 9.2 + 7.0 Hz, H-9a), 3.86 (*dd*, 1H, *J* = 9.2 + 7.0 Hz, H-9b), 2.99 (*dd*, 1H, *J* = 14.1 + 5.0 Hz, H-7’a), 2.84 (*dd*, 1H, *J* = 14.1 + 7.3 Hz, H-7’b), 2.59 (*m*, H-7a), 2.53 (*m*, H-8’), 2.46 (*m*, 2H, H-7b, H-8).

$^{13}C$ NMR, $CDCl_3$ δ [ppm]: 178.4 (C-9’), 147.88 (C-3/C-3’), 147.86 (C-3/C-3’), 146.47 (C-4/C-4’), 146.35 (C-4/C-4’), 131.6 (C-1), 131.3 (C-1’), 122.2 (C-6’), 121.5 (C-6), 109.4 (C-2’), 108.8 (C-2), 108.34 (C-5), 108.27 (C-5’), 71.1 (C-9), 46.5 (C-8’), 41.3 (C-8), 38.4 (C-7), 34.8 (C-7’).

*(1R,2S,3R,6S)-1-(hydroxymethyl)-7-oxabicyclo[4.1.0]hept-4-ene-2,3-diol*, (**5)**:

$^{1}H$ NMR, $CD_3OD$ δ [ppm]: 5.94 (*ddd*, 1H, *J* = 9.8 + 3.8 + 2.7 Hz, H-5), 5.85 (*dt*, 1H, *J* = 9.8 + 1.7 Hz, H-5), 4.09 (*ddd*, 1H, *J* = 8.1 + 2.8 + 1.7 Hz, H-3), 4.05 (*d*, 1H, *J* = 12.1 Hz, H-7a), 3.78 (*d*, 1H, *J* = 8.4 Hz, H-2), 3.71 (*d*, 1H, *J* = 12.1 Hz, H-7b), 3.41 (*dd*, 1H, *J* = 3.8 + 2.0 Hz, H-6).

$^{13}C$ NMR, $CD_3OD$ δ [ppm]: 138.8 (C-4), 124.1 (C-5), 74.2 (C-2), 72.4 (C-3), 63.2 (C-1), 61.5 (C-7), 54.3 (C-6).

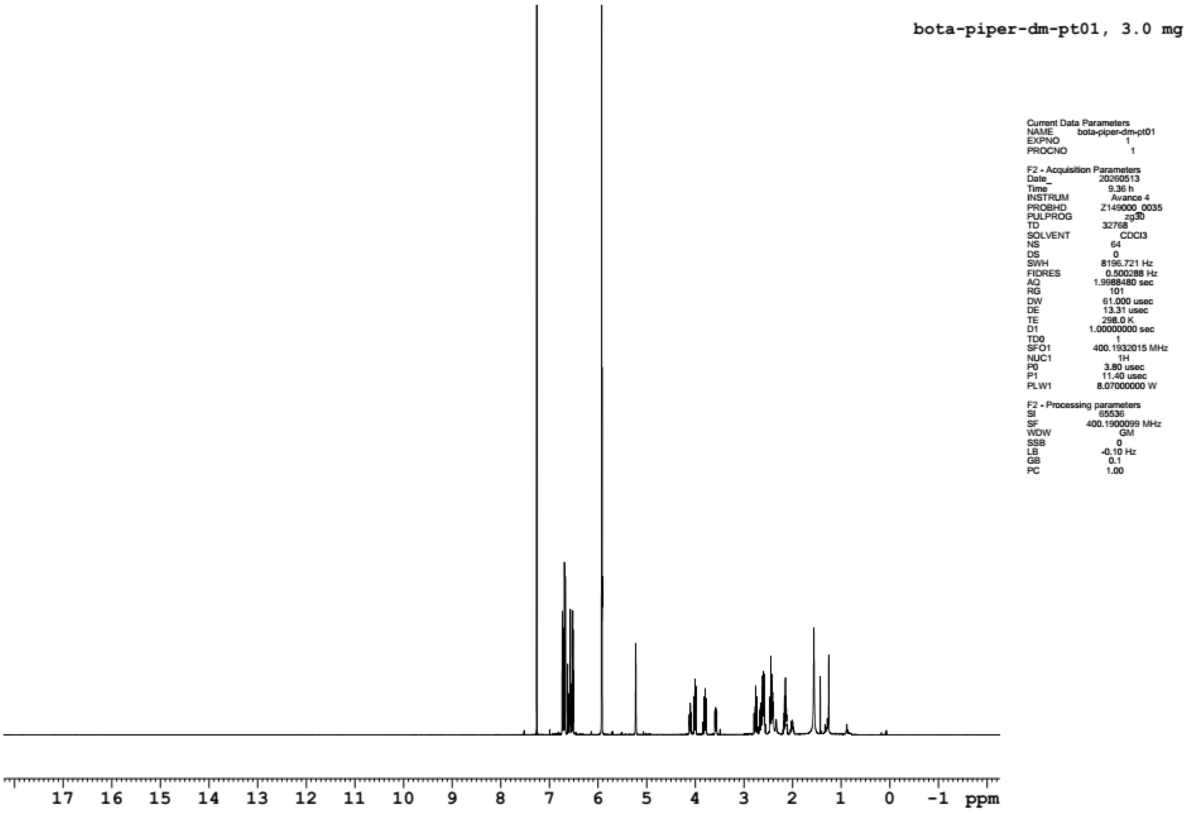


Fig. S3: $^{1}H$ NMR spectrum of cubebin, (**1**)

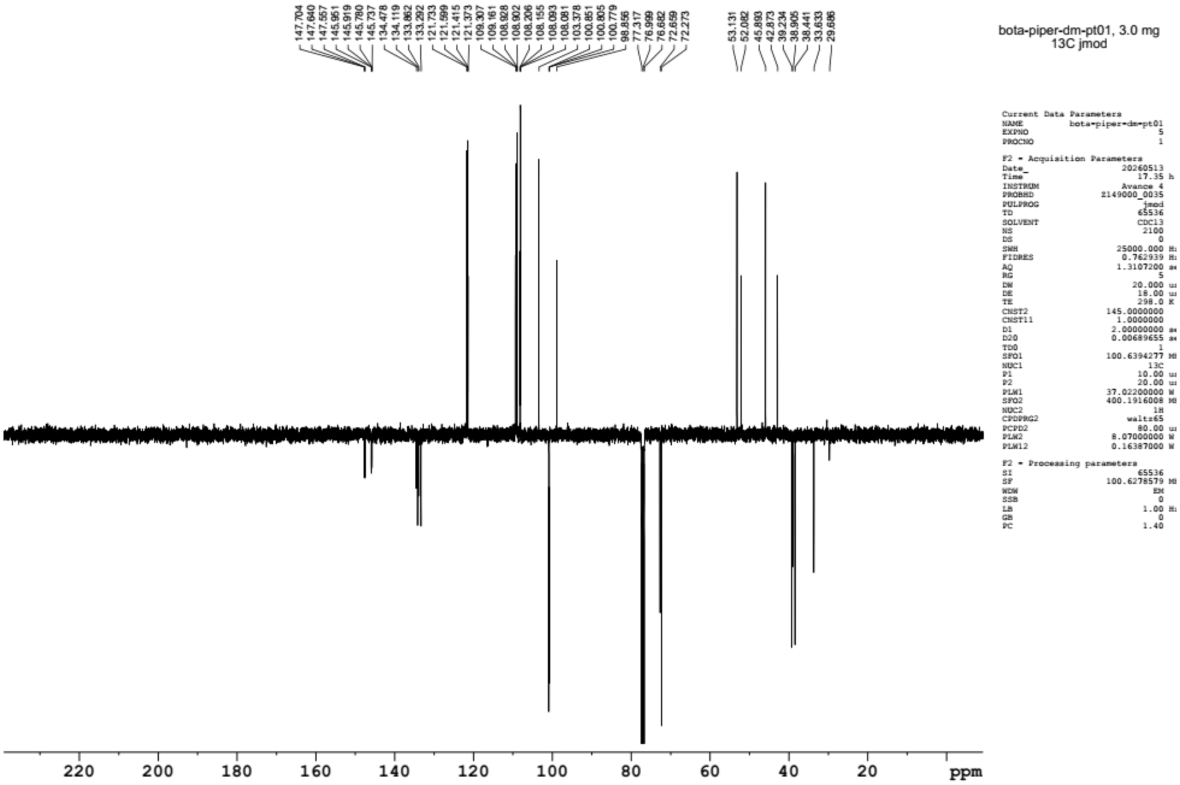


Fig. S4: $^{13}C$ NMR spectrum of cubebin, (**1**)

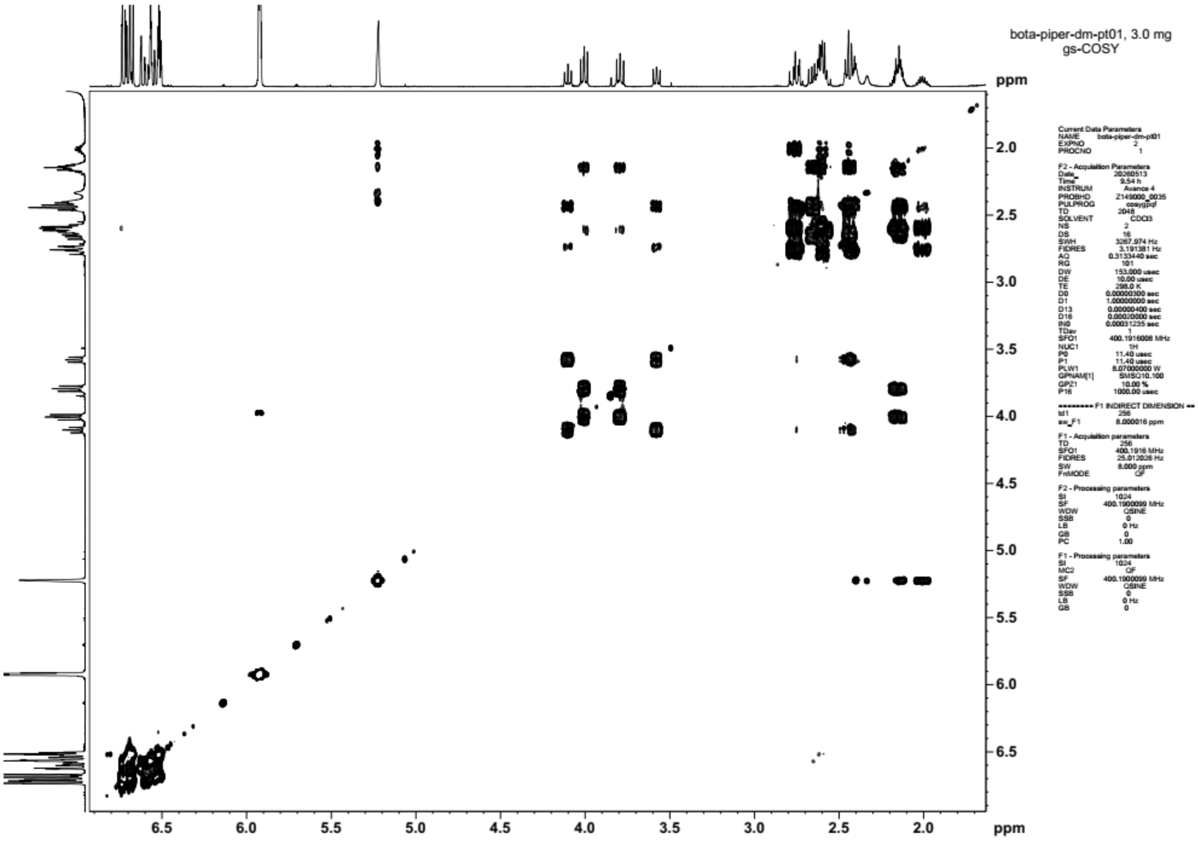


Fig. S5: COSY spectrum of cubebin, (**1**)

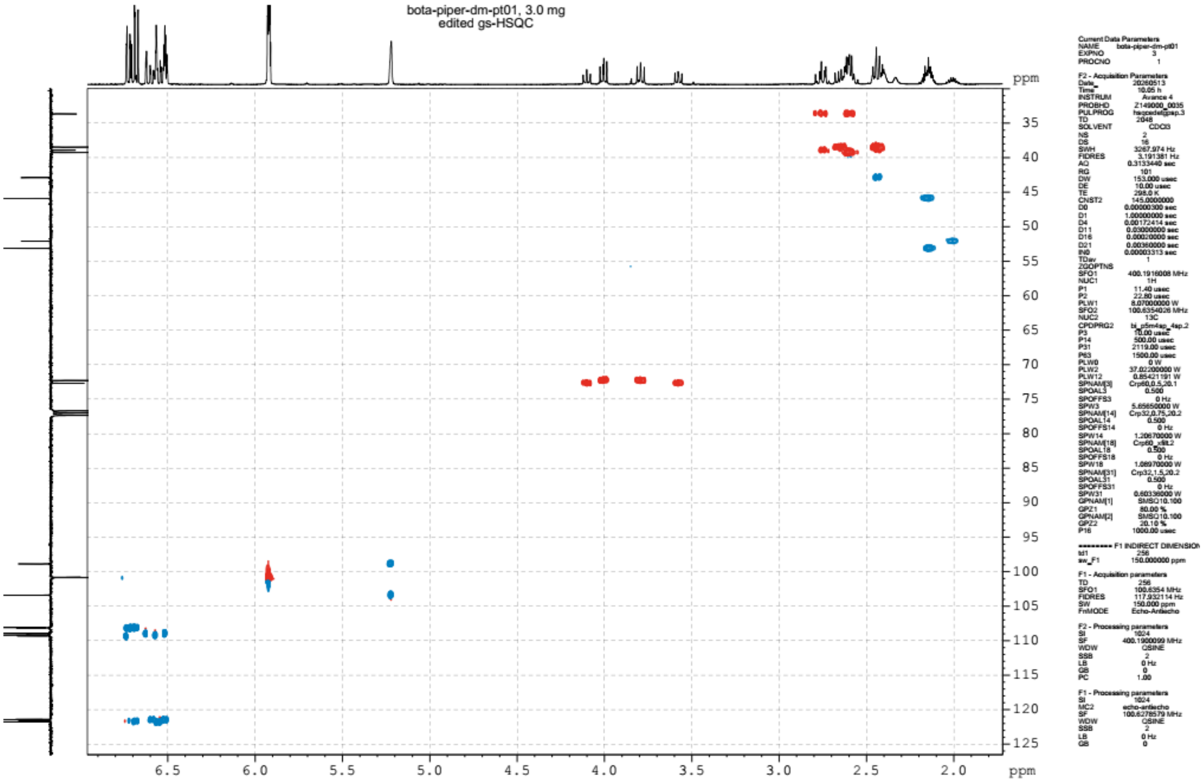


Fig. S6: edited gs-HSQC spectrum of cubebin, (**1**)

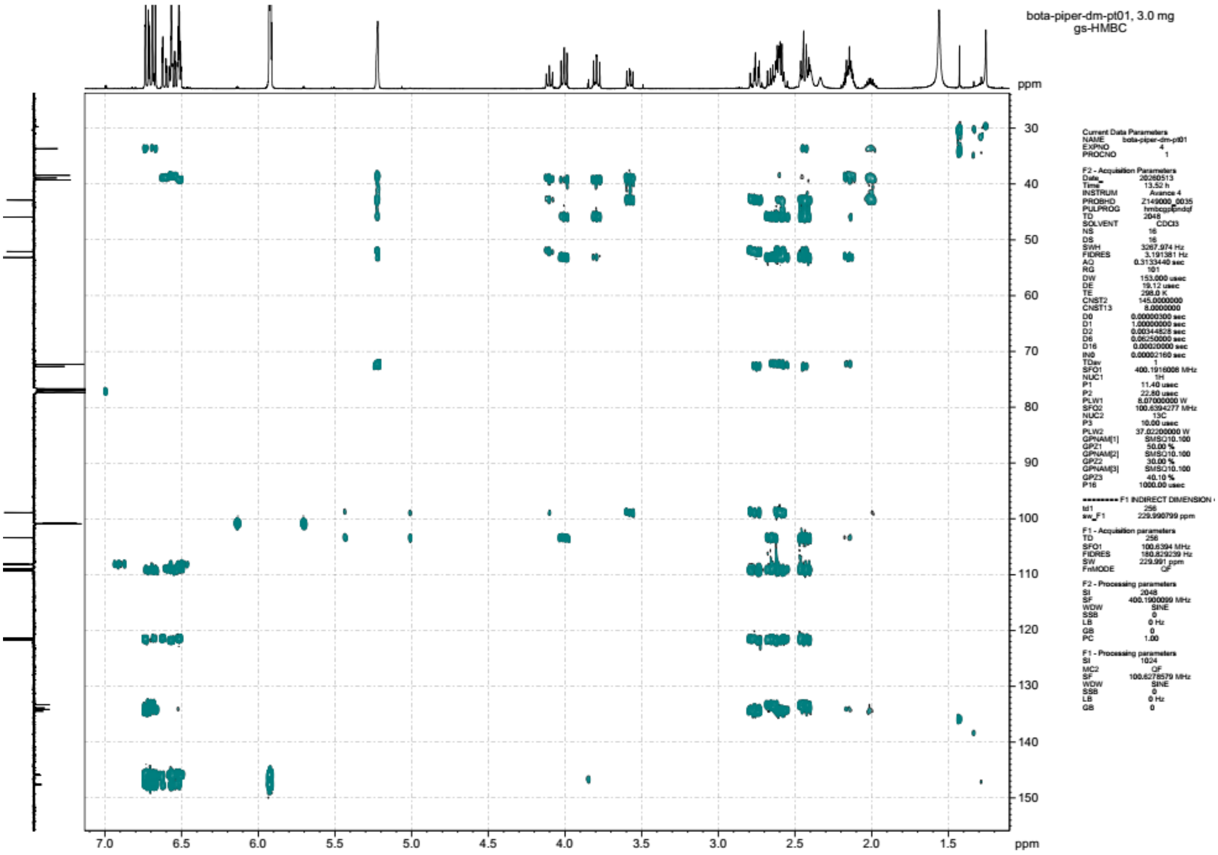



Fig. S7: gs-HMBC spectrum of cubebin, (**1**)

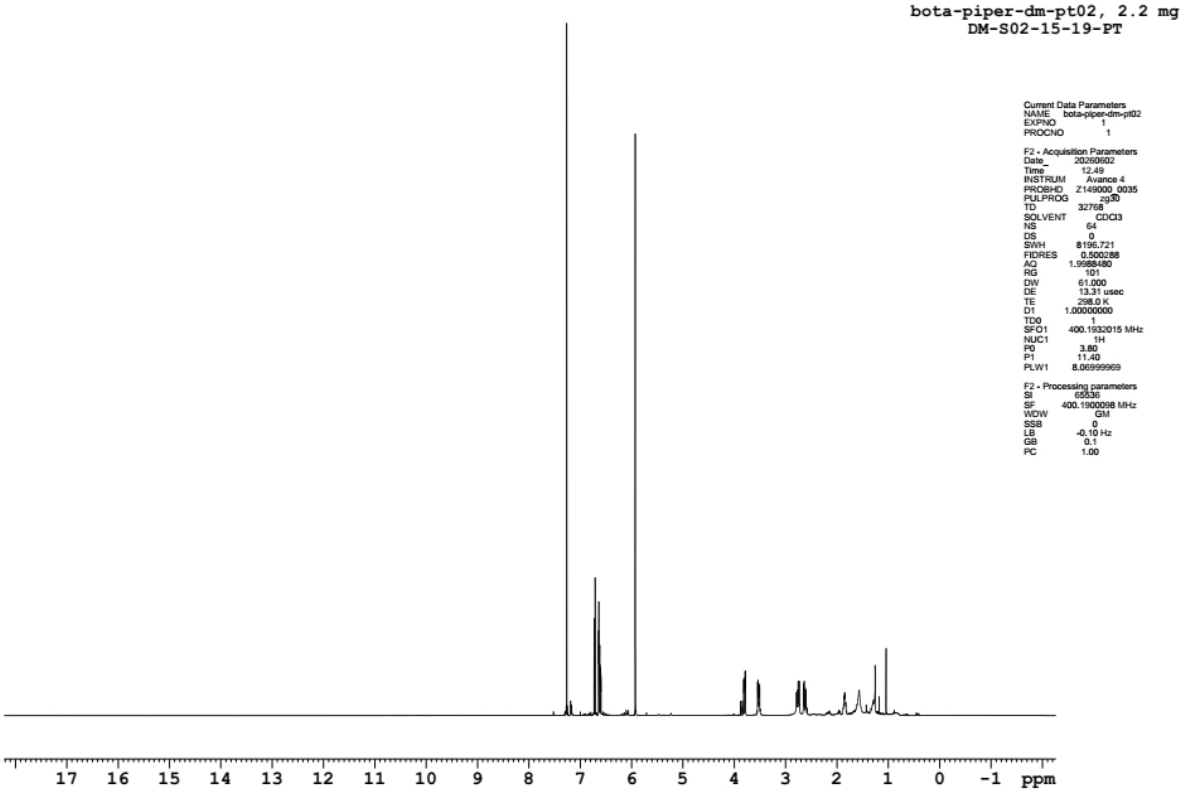



Fig. S8: $^1H$ NMR spectrum of dihydrocubebin, (**2**)

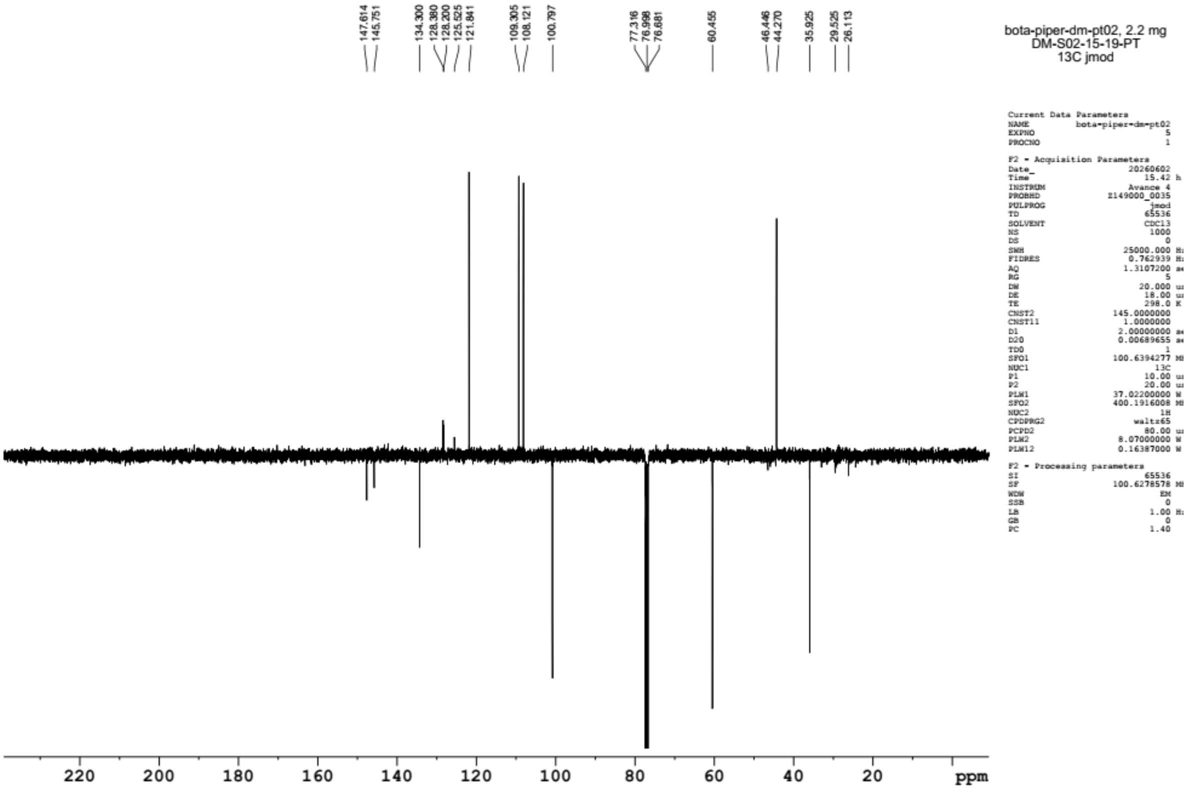


Fig. S9: $^{13}C$ NMR spectrum of dihydrocubebin, (**2**)

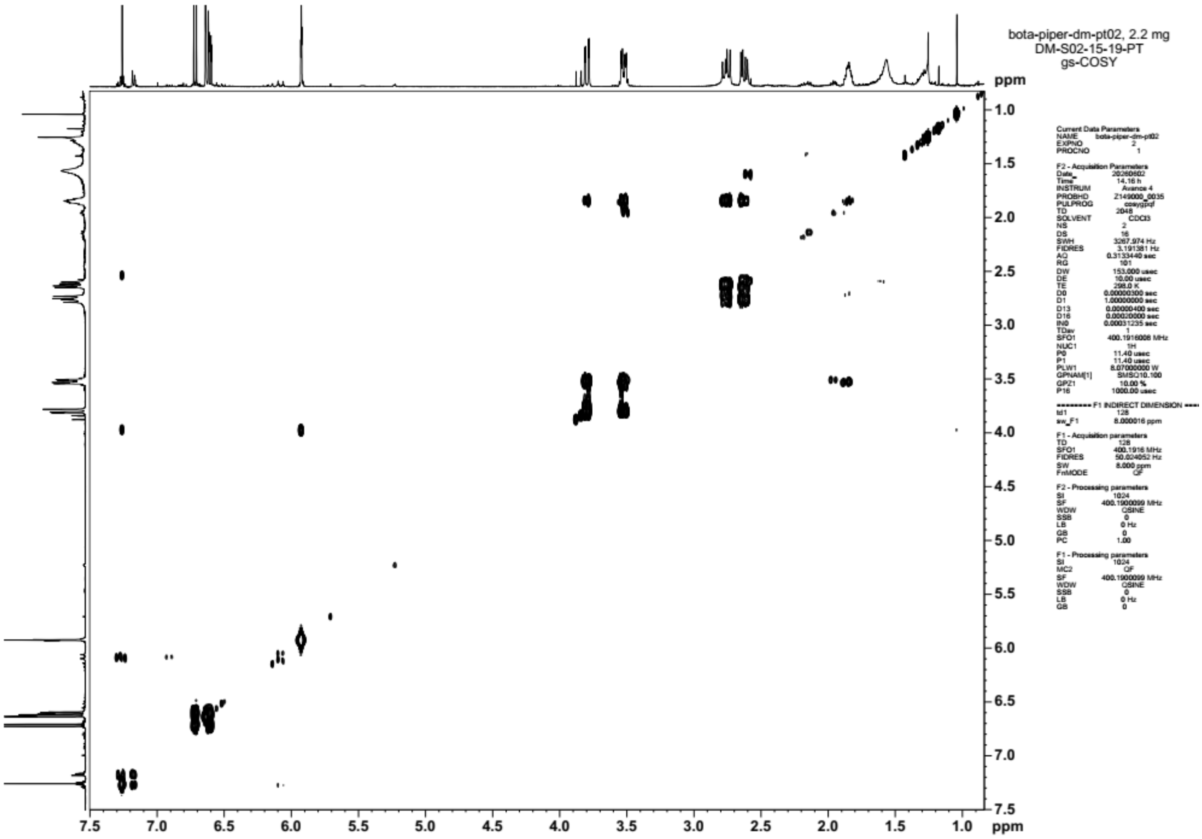


Fig. S10: COSY spectrum of dihydrocubebin, (**2**)

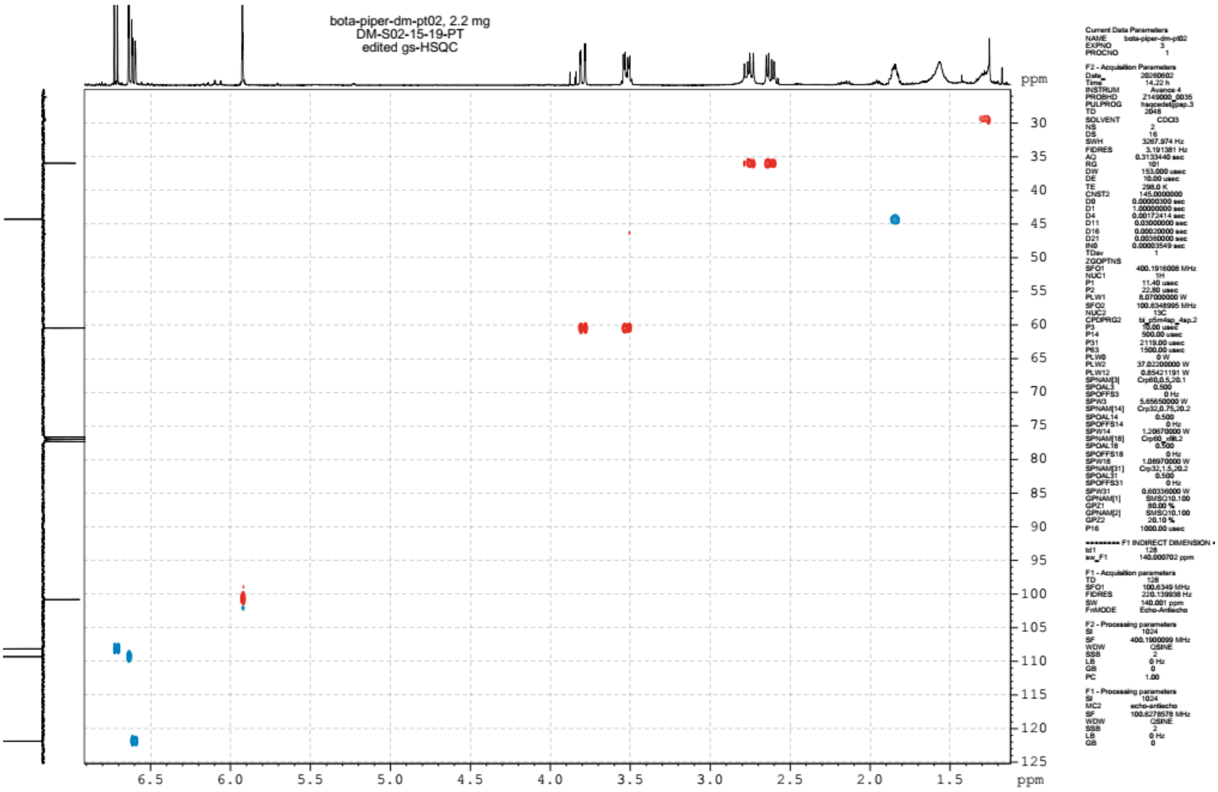


Fig. S11: edited gs-HSQC spectrum of dihydrocubebin, (**2**)

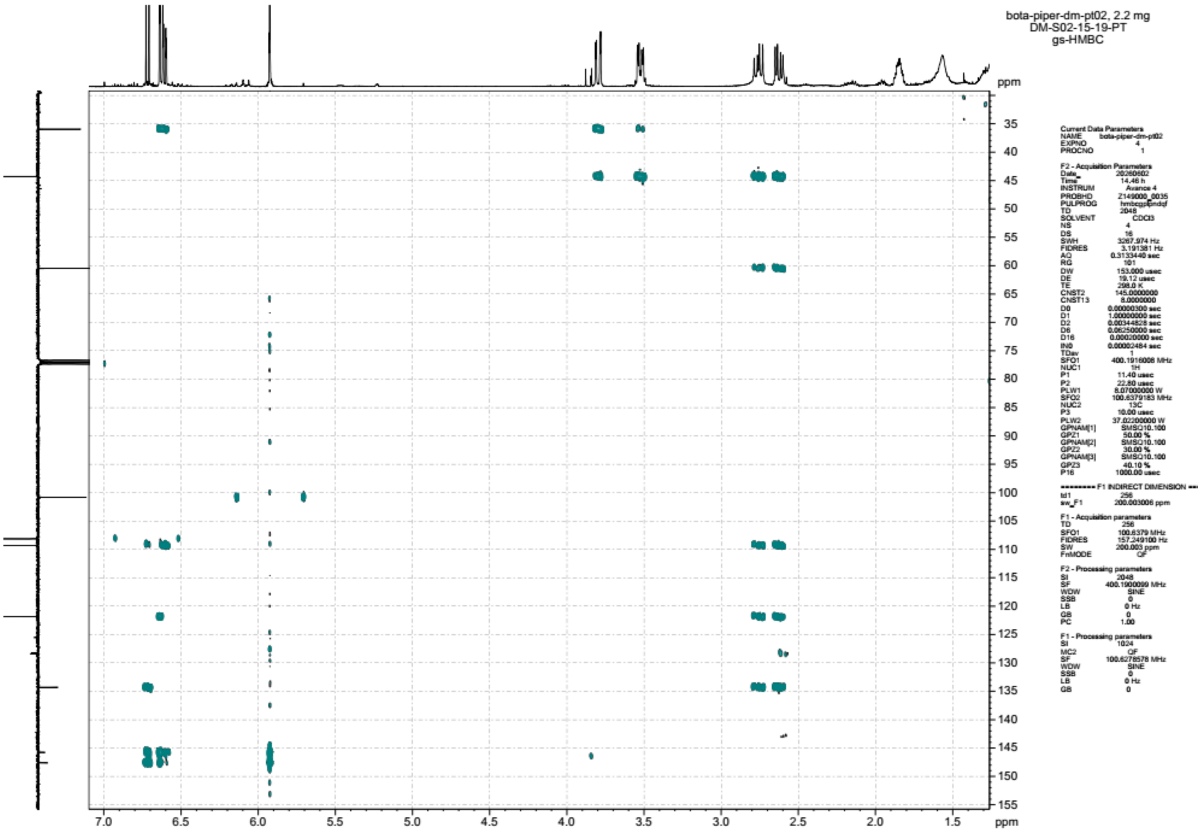


Fig. S12: gs-HMBC spectrum of dihydrocubebin, (**2**)

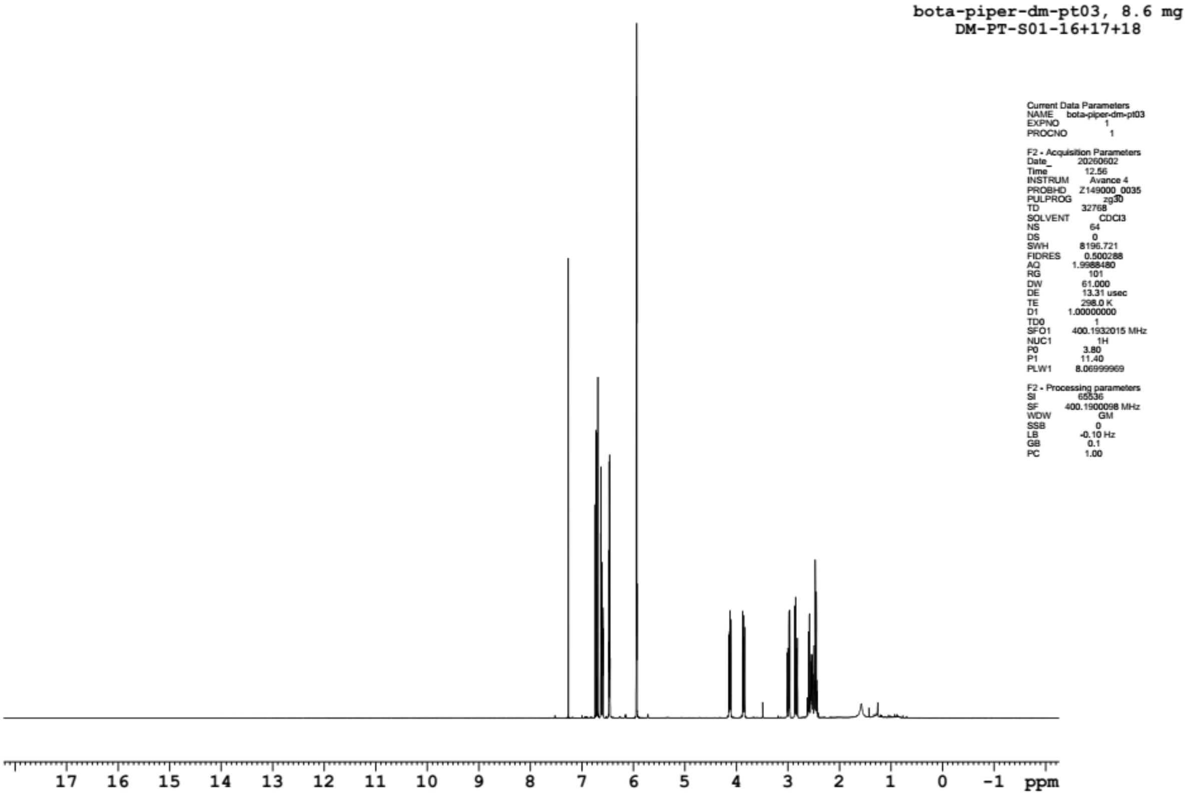


Fig. S13: $^{1}H$ NMR spectrum of hinokinin, (**3**)

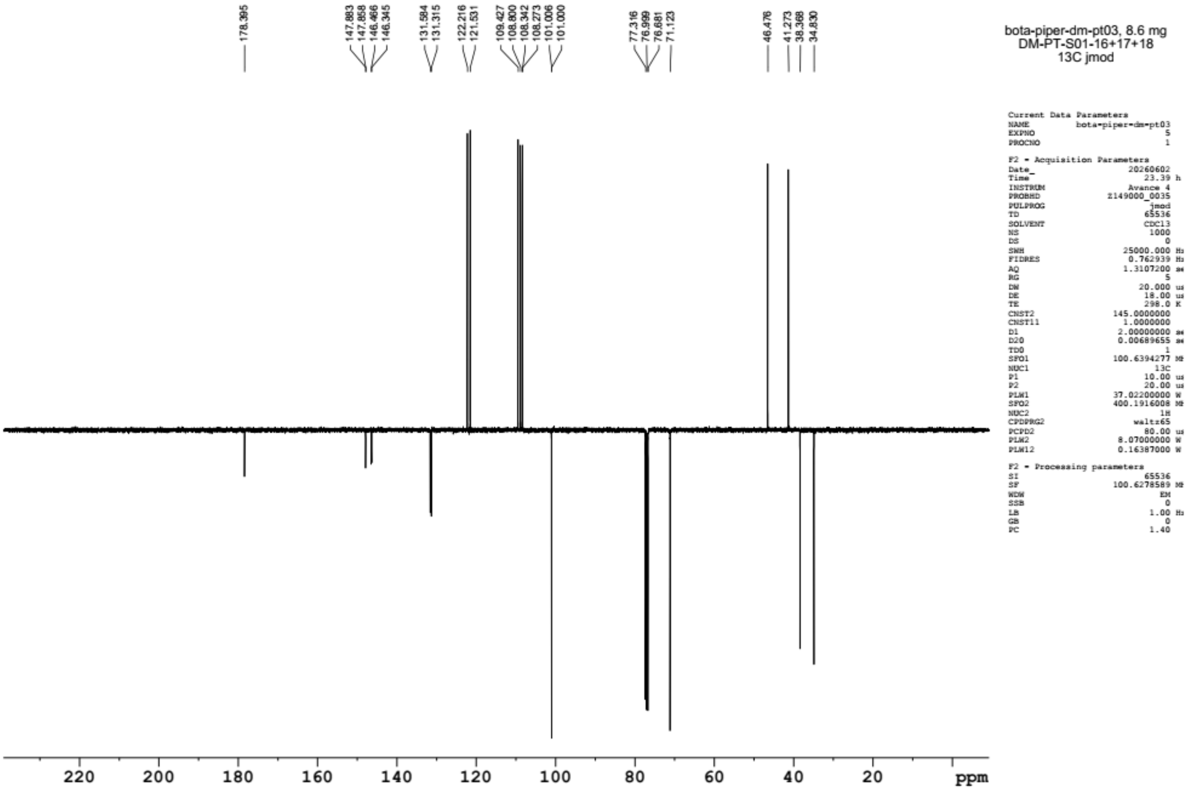


Fig. S14: $^{13}C$ NMR spectrum of hinokinin, (**3**)

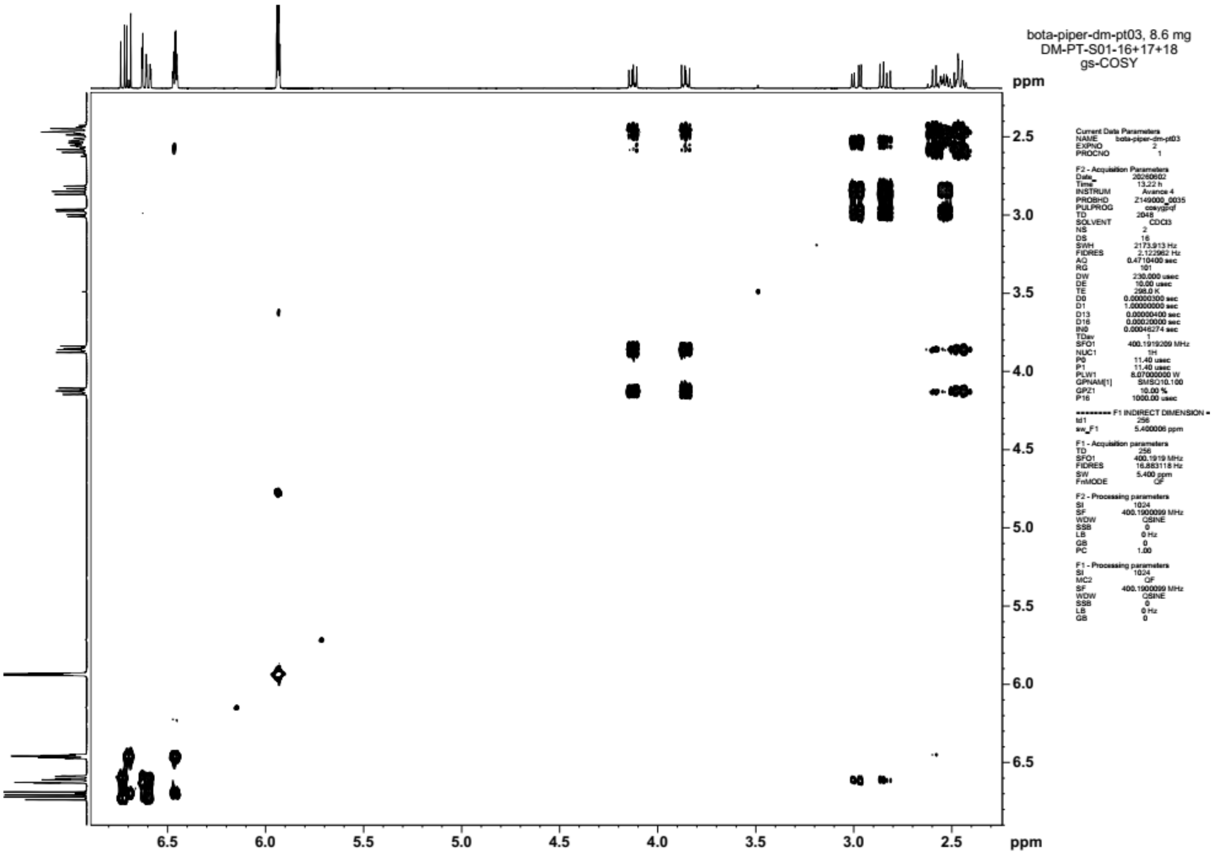


Fig. S15: COSY spectrum of hinokinin, (**3**)

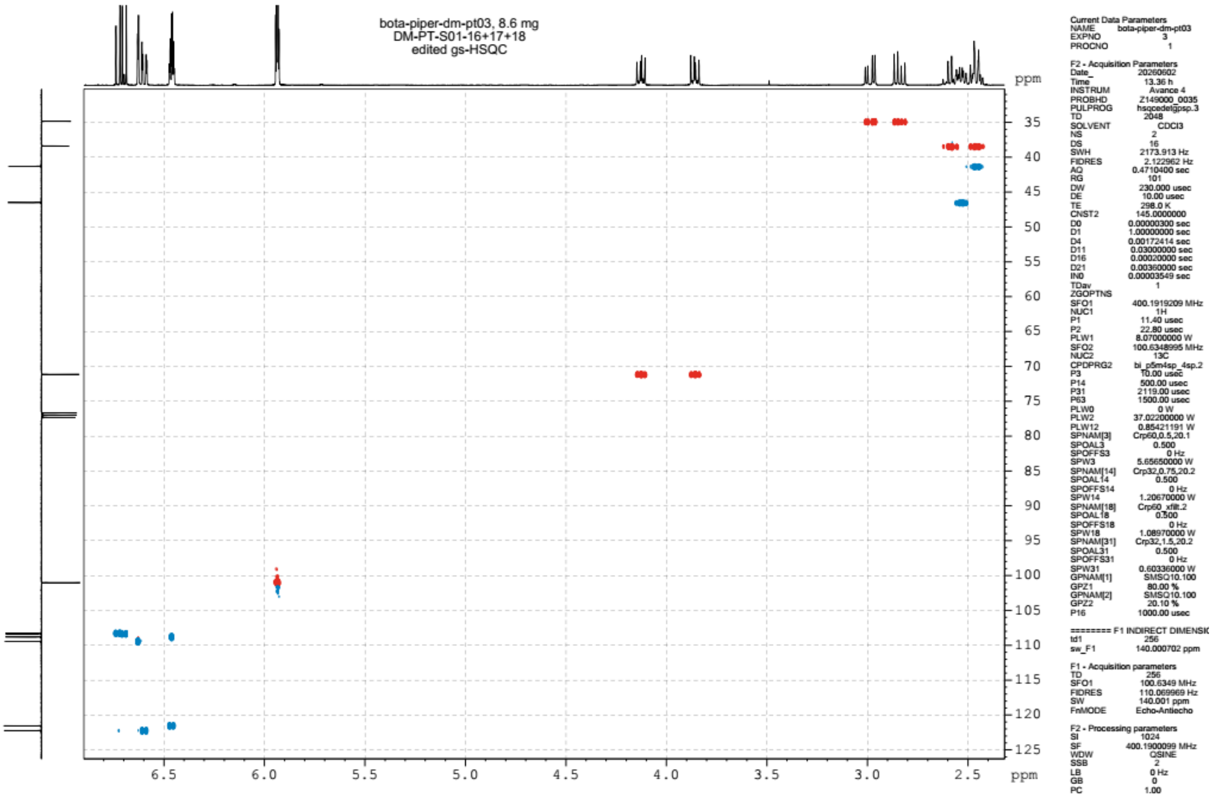


Fig. S16: edited gs-HSQC spectrum of hinokinin, (**3**)

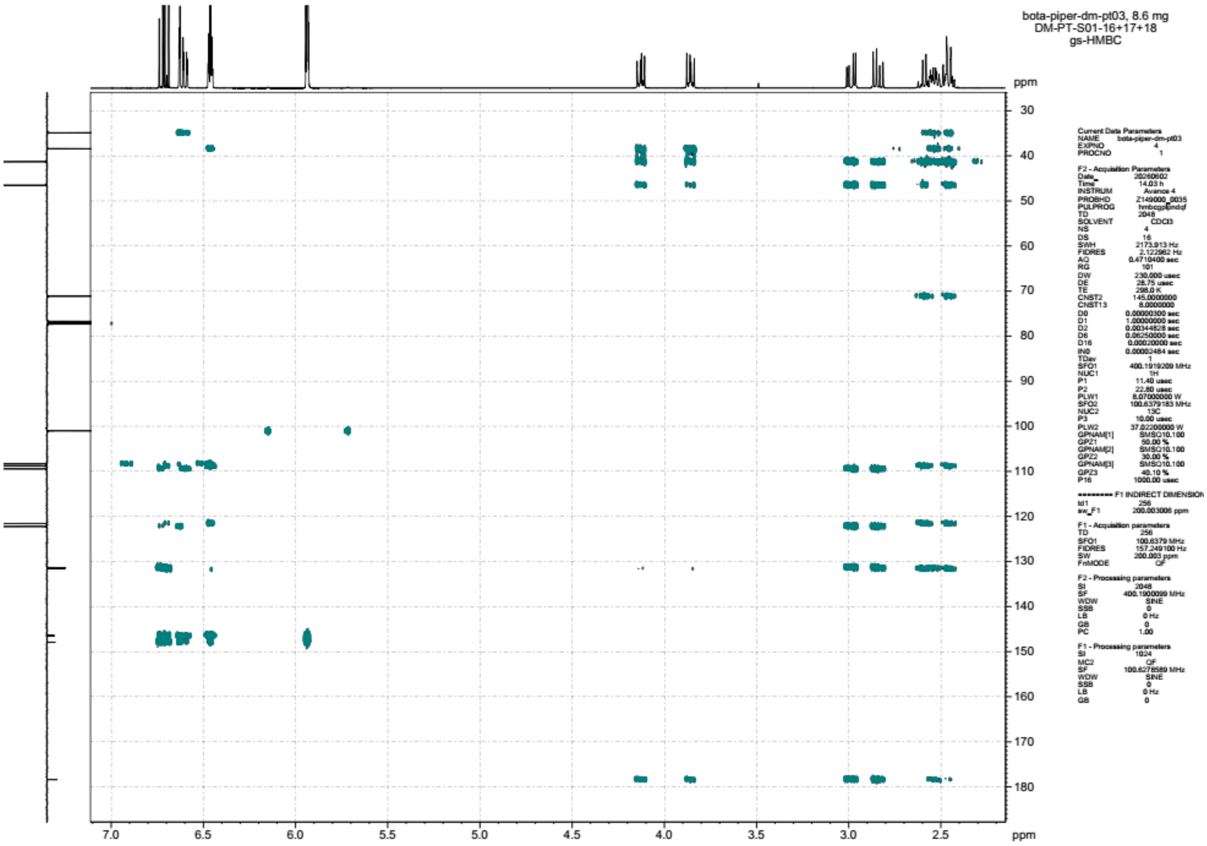


Fig. S17: gs-HMBC spectrum of hinokinin, (**3**)

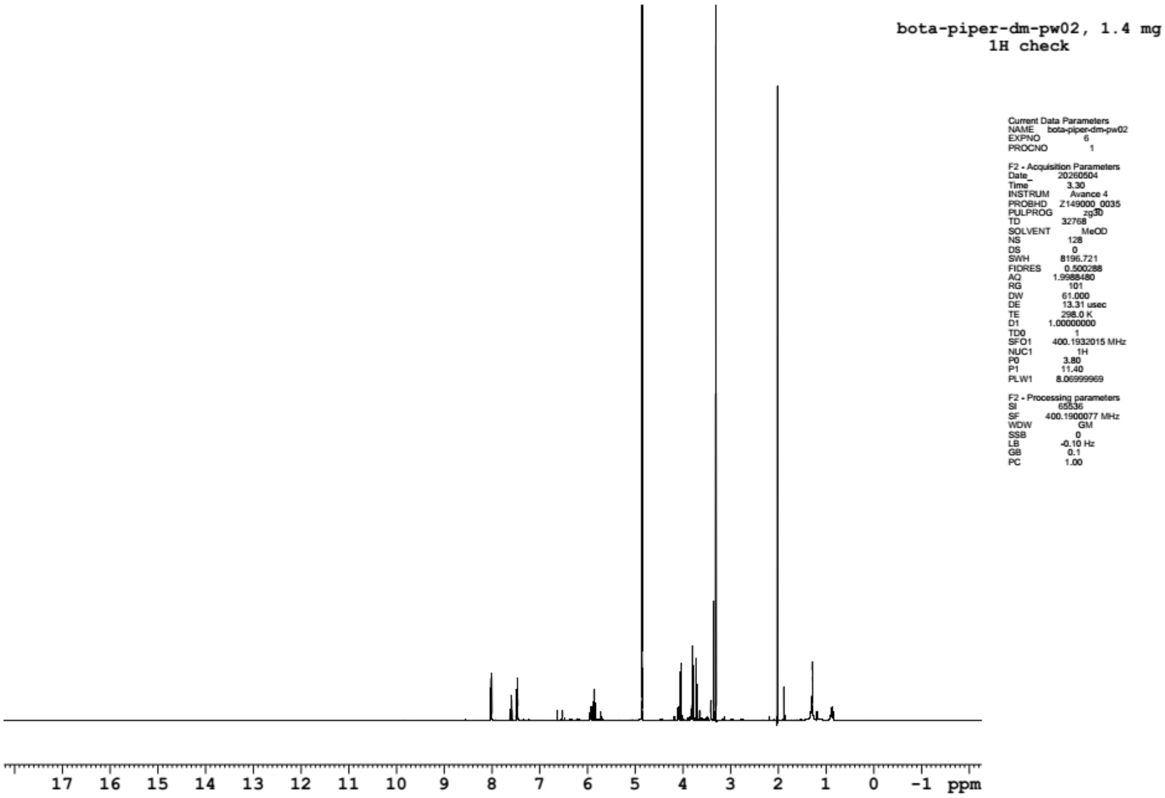


Fig. S18: $^1H$ NMR spectrum of **6**

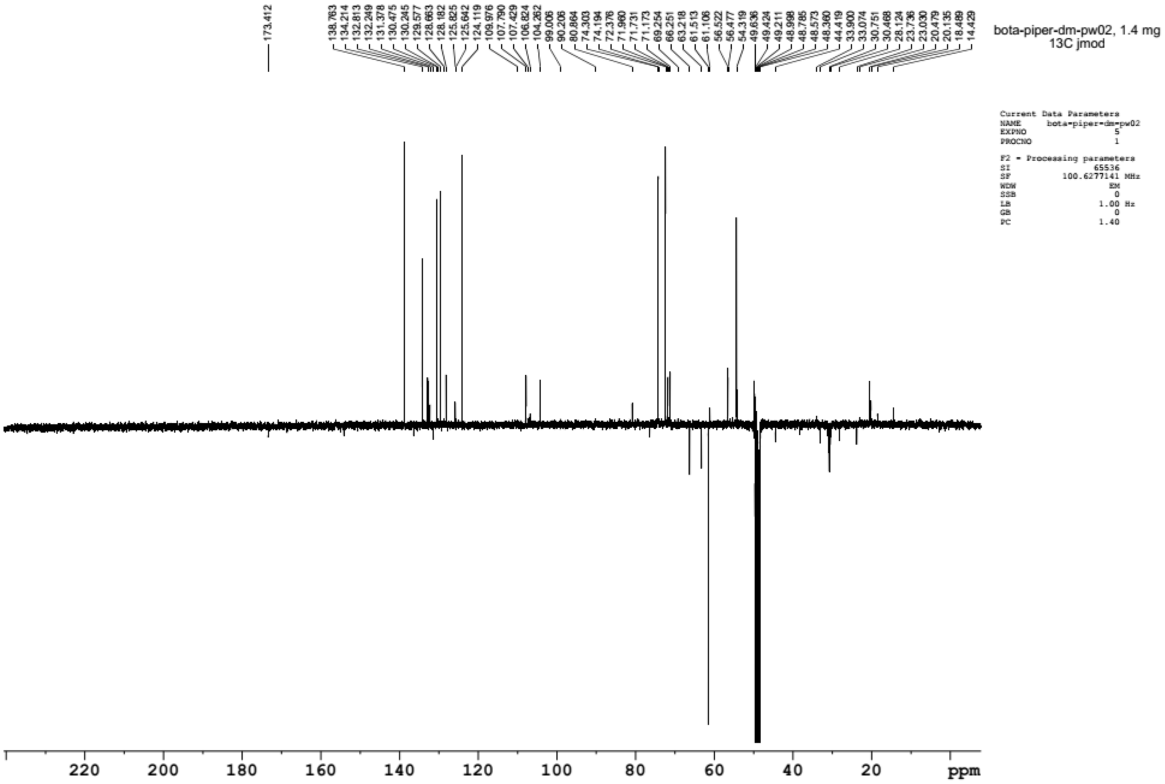


Fig. S19: $^{13}C$ NMR spectrum of **6**

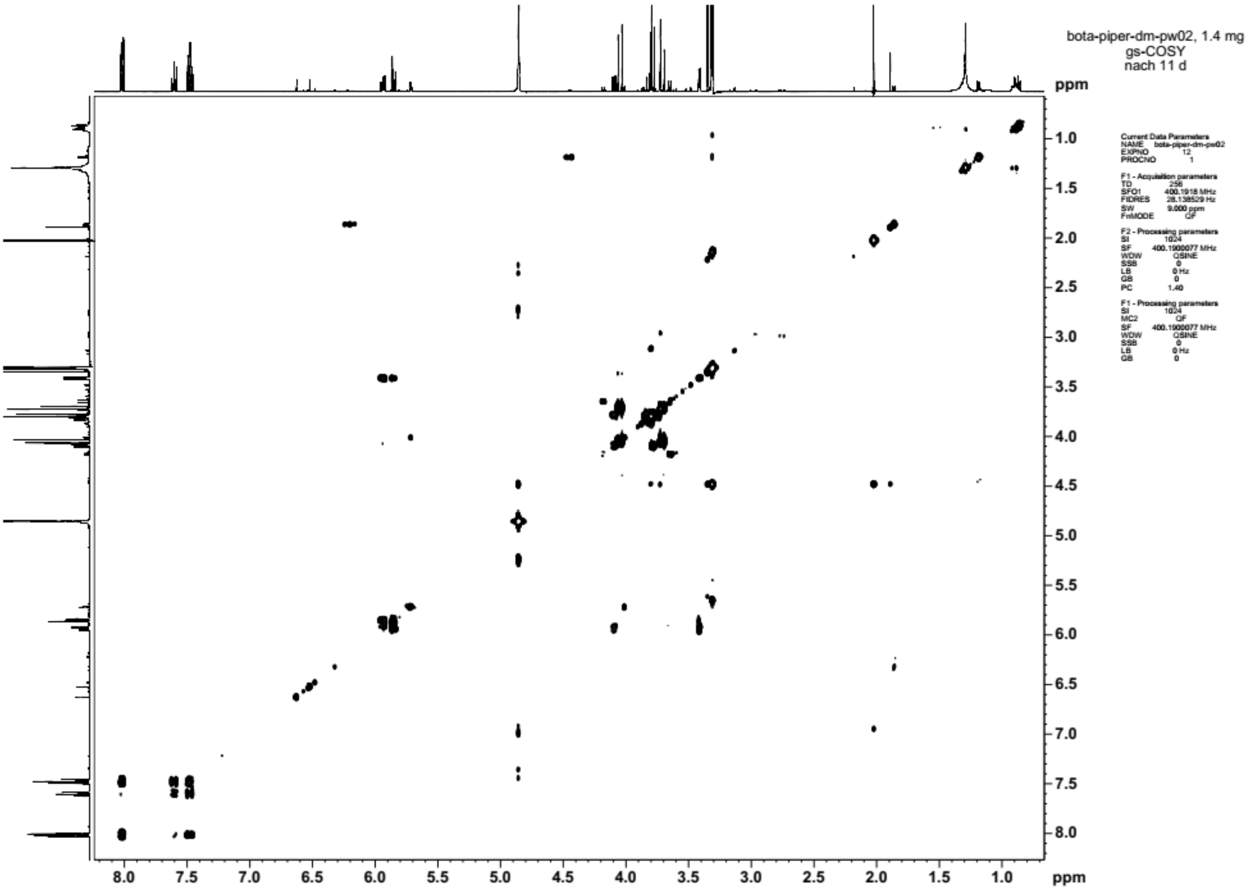


Fig. S20: COSY spectrum of **6**

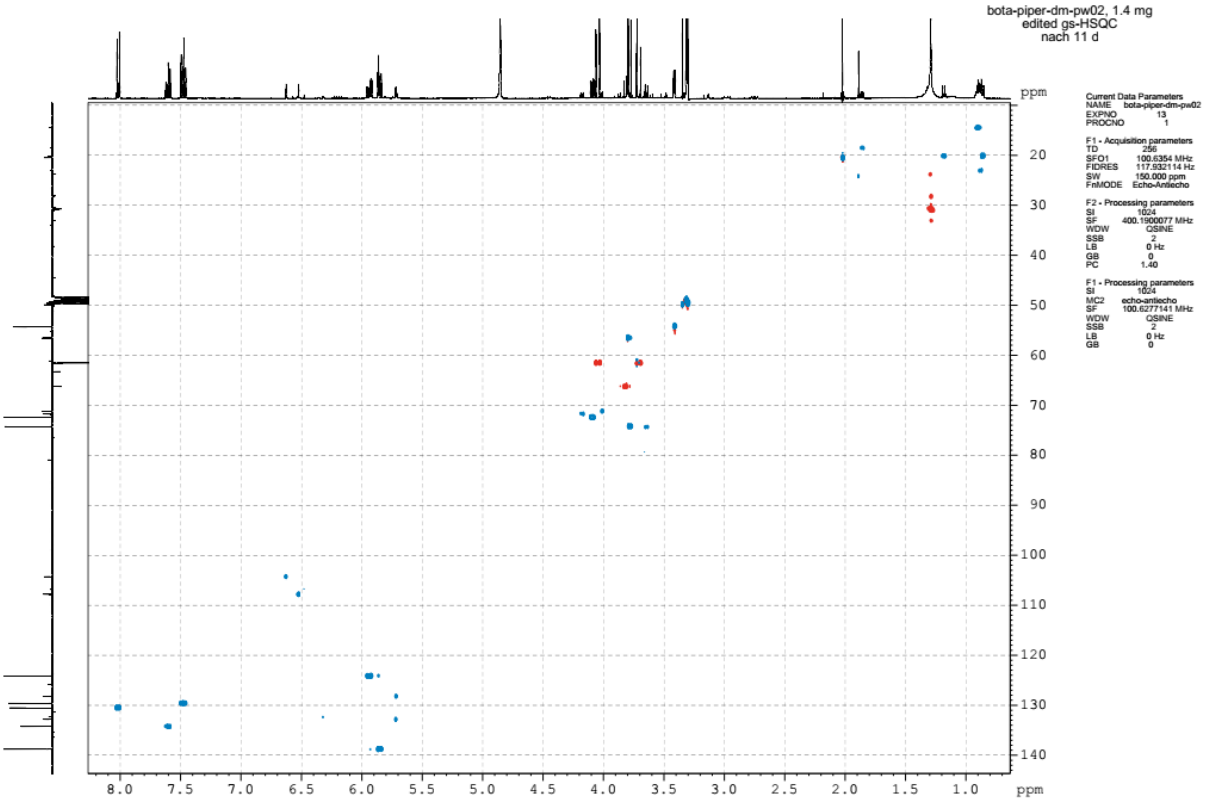


Fig. S21: edited gs-HSQC spectrum of **6**

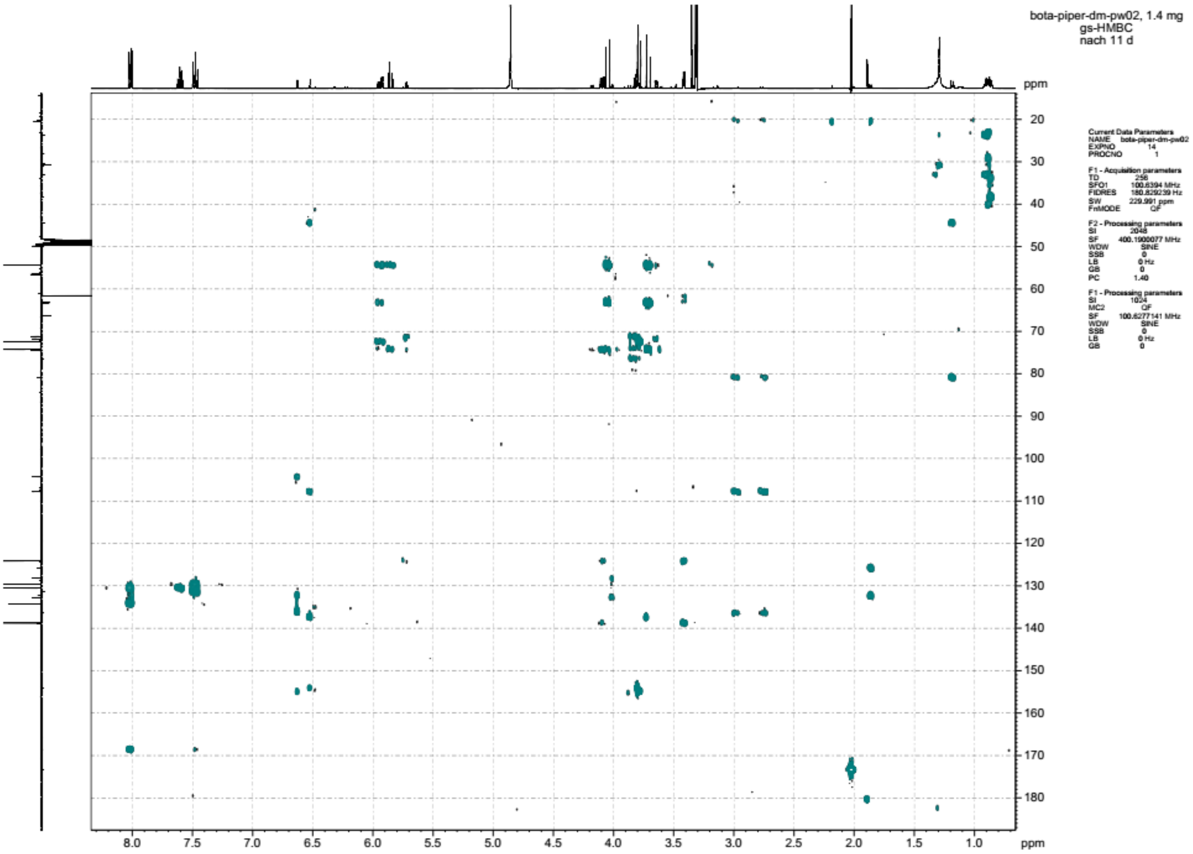


Fig. S22: gs-HMBC spectrum of **6**

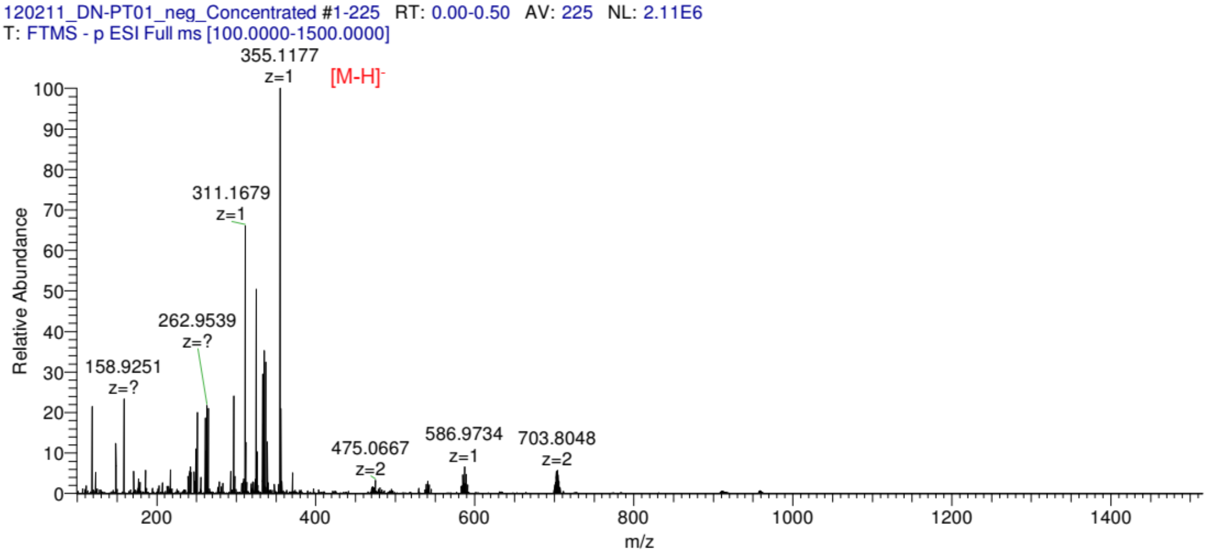


Fig. S23: negative mode ESI spectrum of cubebin, (**1**)

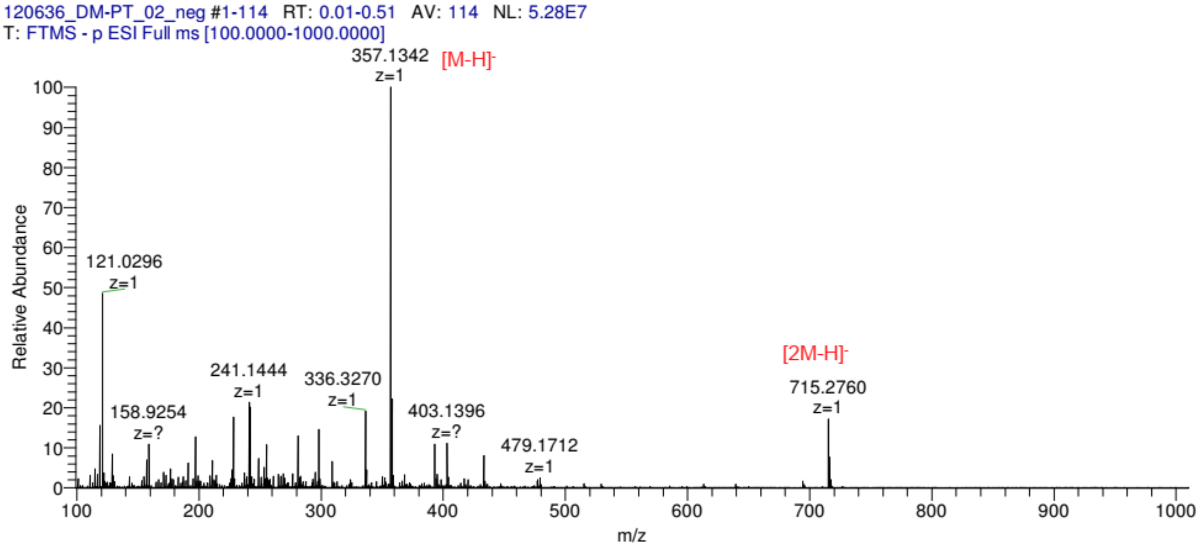


Fig. S24: negative mode ESI spectrum of dihydrocubebin, (**2**)

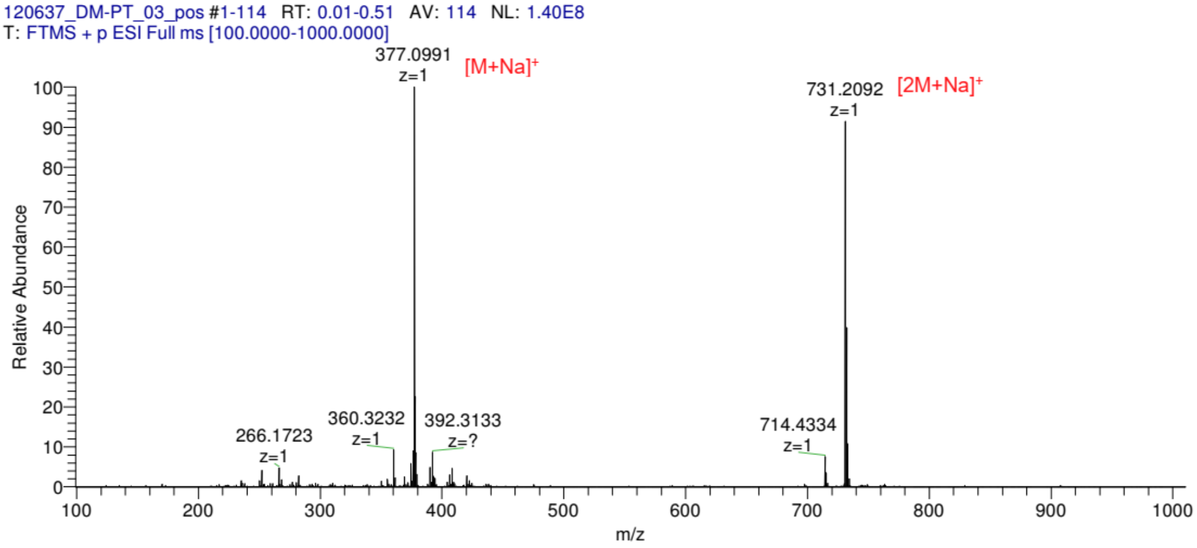


Fig. S25: positive mode ESI spectrum of hinokinin, (**3**)
