## Supplementary figures and images for "Genomic insights into the evolution of gene families involved in piperine biosynthesis in *Piper nigrum* and three Sri Lankan endemic *Piper* species"

### Supplementary Data S2

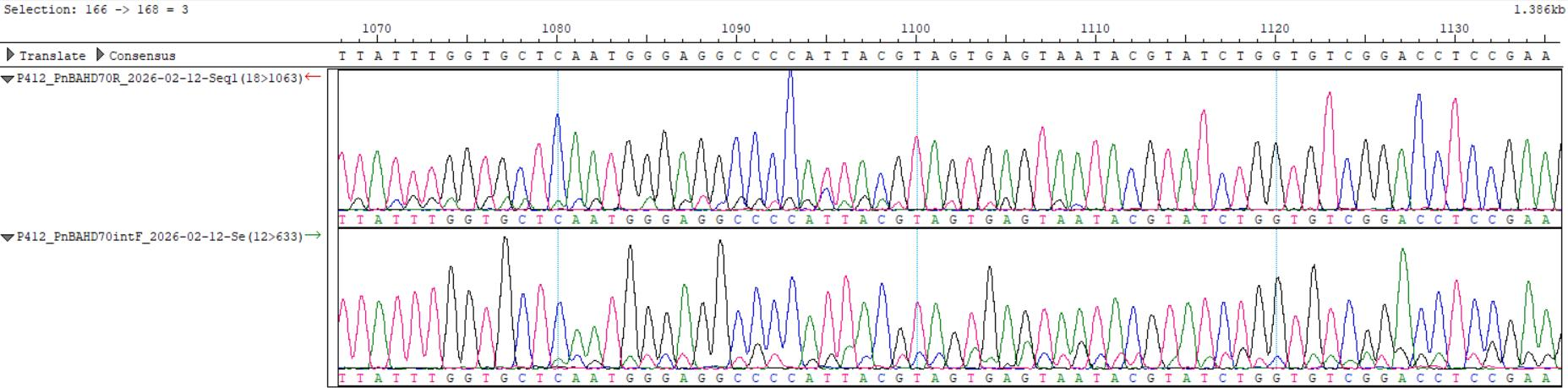
